# Single *in vivo* treatment with an RBM20 binder for nuclear localization rescues dilated cardiomyopathy

**DOI:** 10.64898/2026.12.20.775570

**Authors:** Kai Fenzl, Julian Geilenkeuser, Julia Kornienko, Dong-Jiunn Jeffery Truong, Laura Schraft, Niklas Armbrust, Laura Konrad, Carlos Alfonso-Gonzalez, Martin Großhauser, Xueyi Li, Laura Beatriz Menendez Kury, Florenc Widenmeyer, Marie Bachmaier, Philipp E. Geyer, Leonie Reichart, Kleopatra Rapti, Chiara Krämer, Dirk Grimm, Maarten M.G. van den Hoogenhof, Gil Westmeyer, Lars M. Steinmetz

## Abstract

Genetic variants causing aberrant protein localization often cause pathological phase separation and underlie diverse diseases, yet current therapies remain incomplete. Here, we demonstrate for the first time the therapeutic potential of a *de novo*-designed binder fused to a nuclear localisation signal, which restores nuclear localisation *in vivo* of a disease-associated protein. Using RBM20-associated dilated cardiomyopathy (DCM) as a test case, we show that AAV-mediated cardiomyocyte-specific NLS-fused RBM20 binder expression via a single systemic injection fully rescues cardiac dysfunction in both juvenile and adult mice. Adult mice with an advanced disease state showed full ejection fraction rescue within 4 weeks post treatment, rescuing established heart failure, and not merely preventing it. Single-nucleus RNA-sequencing revealed a reduced cardiomyocyte stress signature, restored contractile gene expression and partial normalisation of the ventricular cardiomyocyte transcriptome toward wild-type. These results establish a mutation-agnostic therapeutic framework with the potential to reverse the pathomechanism for diseases driven by protein mislocalization and aberrant phase separation.

## Introduction

Genetic variants that disrupt protein localization underlie a wide spectrum of human diseases, from neurodegeneration (e.g., FUS, TDP-43, TAU) to cancer (e.g., TP53, BRCA1, PTEN) and cardiomyopathies (e.g., LMNA, RBM20)^1–3^. Mislocalization of these key proteins contributes directly to cellular dysfunction and disease progression. Importantly, restoring protein localization has been shown to alleviate disease phenotypes in models of FUS and TDP-43 pathogenic variants^4^, as well as in RBM20-mediated dilated cardiomyopathy (DCM)^5^, highlighting the therapeutic potential of protein relocalization. Mutations in RNA-binding motif protein 20 (RBM20), a cardiac splicing regulator^6,7^, have been associated with particularly severe forms of DCM, ultimately leading to heart failure. The majority of identified disease-causing RBM20 variants are heterozygous missense mutations that cluster in a conserved stretch of 6 amino acids (PRSRSP) located within the RS-domain^7^. These variants lead to protein mislocalization into cytoplasmic phase-separated ribonucleoprotein granules, which result in a toxic, neomorphic gain-of-function phenotype^3^. The mislocalization causes missplicing of direct RBM20 targets, including genes regulating sarcomere structure (e.g., *TTN*), electrical activity and ion homeostasis (e.g., *RYR2, CACNA1C*), mitochondrial function (e.g., *IMMT*), and signal transduction (e.g., *CAMK2D*)^8,9^.

We previously showed that enhancing RBM20 nuclear import via overexpression of Transportin-3 (TNPO3), a native RBM20 nuclear import receptor, alleviated the known splicing deficiency and abolished cytoplasmic granule formation^5^. The improved nuclear import rescued DCM disease phenotypes in several mouse models with pathogenic *RBM20* variants^5^. However, TNPO3 overexpression failed to rescue a severely mislocalized variant R636Q in homozygous mice (human ortholog: R634Q). The observed lack of rescue is likely due to the RS domain serving as the TNPO3 binding site and the R634Q variant strongly disrupting this interaction^10^. However, we and others have shown that genetically fusing a nuclear localization signal (NLS) directly to such RS-mutants can rescue the mislocalization and missplicing phenotype^10,11,12^. A recent study achieved partial rescue of the DCM phenotype in mice by using antisense oligonucleotides (ASO) to deplete global RBM20 expression, leading to a reduction of RBM20 granules^13^. However, ASO treatment did not restore splicing functionality but rather deteriorated it, in line with only partial restoration of heart function in mice, suggesting that this strategy alone is insufficient for complete reovery^13^. In addition, heterozygous *RBM20* truncating variants are implicated in DCM in humans, albeit conferring milder disease severity^14^, thereby supporting the idea that loss-of-splicing is linked to the disease phenotype, but cytoplasmic granules seem to be the main driver of disease severity. The same trend of a milder but consistent DCM phenotype was seen in RBM20 knockout rodent models^15,16^. These findings highlight the need for a universal strategy enabling RBM20 specific granule depletion and simultaneous splicing restoration, optimally applicable for all pathogenic mislocalizating RBM20 variants.

Here, we aimed to develop a universal, mechanism-driven strategy to treat DCM caused by mislocalized, yet splicing-capable RBM20 variants after correct localization to the nucleus, like those in the RS domain^10,11,12^. Using advances in artificial *de novo* binder design^19^, we provide the first proof-of-concept for a rationally engineered binder capable of transporting mislocalized RBM20 to the nucleus, which reverses heart dilation and alleviates already established heart failure in DCM-mice after a single treatment.

## Results

### RBM20 binder design and *in cellulo* validation

To obtain a binder applicable for all mislocalizing RBM20-RS variants, we focused on the evolutionarily conserved and structured L-rich domain of RBM20 as the target for the binder design. No pathogenic, possibly damaging variants have been reported in ClinVar^20^ for the L-rich domain, as well as no hindering post-translational modifications according to the PhosphoSitePlus database^21^ (**Fig. 1a**). Applying RFdiffusion^19^, we designed several RBM20 binder candidates, which were fused to a MYC-derived nuclear localization sequence (NLS) to enable TNPO3-independent nuclear import (**Fig. 1b**, see Methods). Initial tests in HEK293T cells stably expressing fluorescently tagged pathogenic RBM20 RS-domain variants, showed a significant relocalization potency for multiple transient transfected binder candidates (**Fig. 1c,d**). The NLS-binders were also applied in HEK293T cells expressing an RBM20^P638L^ variant lacking the L-rich domain, which yielded no relocalization, validating the target specificity of our binder design (**Fig. 1c,d**). Relocalization was reproducible across RS-domain pathogenic variants (RBM20^P638L^ and RBM20^R634Q^), indicating the expected universal applicability by targeting the L-rich domain (**Fig. 1d**). Notably, relocalization was strictly dependent on the presence of the NLS tag and was absent if the tag was missing (**Fig. 1d)**.

**Figure 1:**
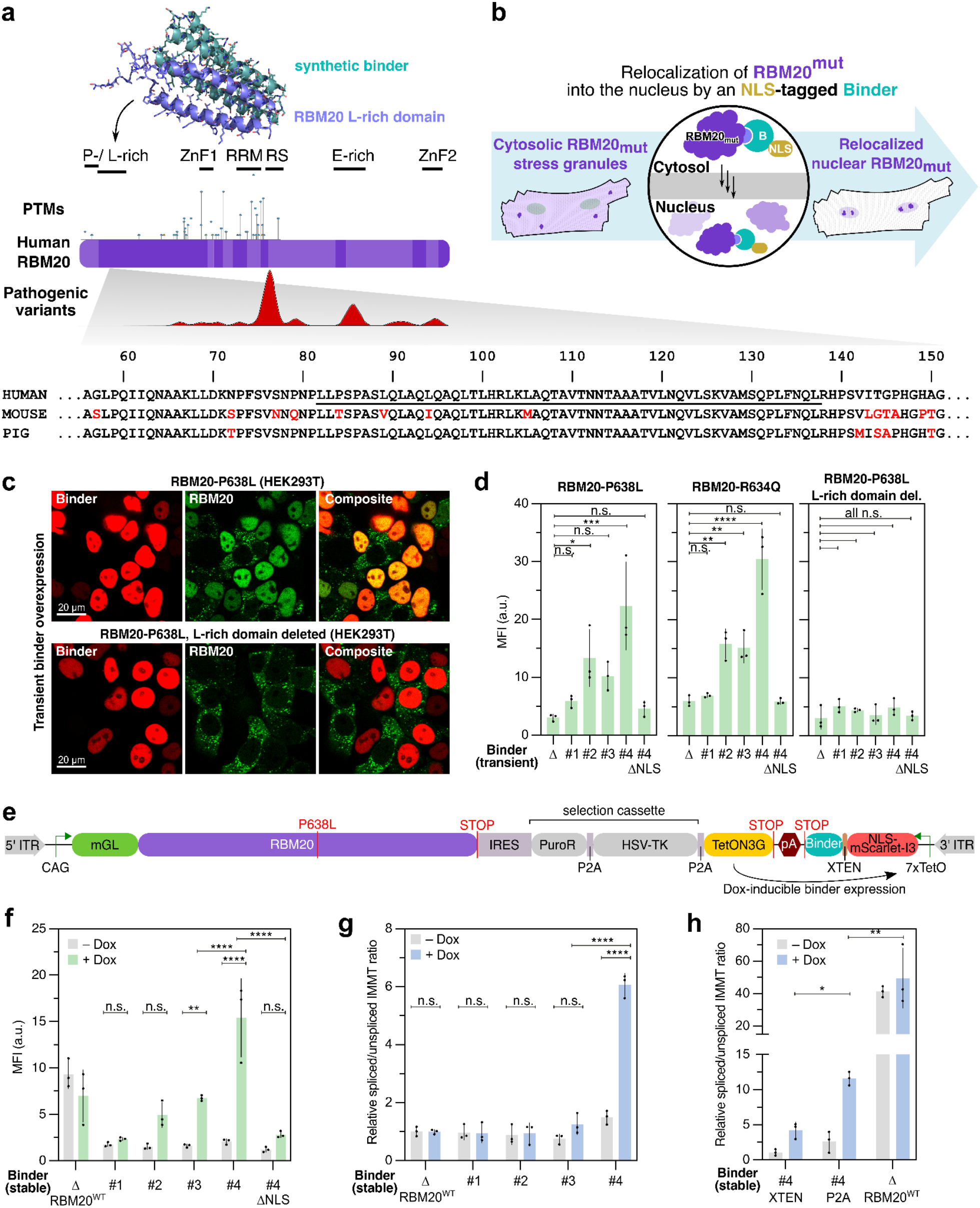
*De novo* binder design and validation. **(a)** (Top) Binding of the *de novo* designed RBM20 L-rich domain binder. (Middle) RBM20 protein domain annotation and exon structure highlighted in purple, with density plot of RBM20 missense variant annotations from ClinVar^20^ and posttranslational modifications from PhophositePlus^20^ (both accessed August 2025). (Bottom) Alignment of the *RBM20* L-rich domain of *Homo sapiens*, *Mus musculus* and *Sus scrofa*. Divergences are highlighted in red, the predicted binding region of the binder is marked with an underscore. **(b)** Binder induced RBM20 relocalization model. Cytoplasmic RBM20 is transported to the nucleus via the NLS-tagged RBM20 binder. **(c)** Confocal microscopy of HEK293T cells carrying PiggyBac transposon construct for stable expression of mGreenLantern-RBM20^P638L^, comparing the expression of an mScarlet-I3-tagged binder with a non-expressing control. **(d)** Quantification of the nuclear re-localization of heterologously expressed mGreenLantern-RBM20^P638L^ (left), mGreenLantern-RBM20^R634Q^ (middle), mGreenLantern-RBM20^P638L^ with a L-rich domain deletion (right), in HEK293T cells from confocal microscopy images after transfection with multiple binder candidates. The median fluorescence intensity (MFI) was calculated from all clearly segmented nuclei across each image, from three replicate images per condition (see *Methods*). Results of Bonferroni MCT after two-way ANOVA are indicated (\*\*\*\**p* < 0.0001; \*\**p* < 0.01; n.s. *p* > 0.05). a.u., arbitrary units. The Δ symbol indicates the absence of the binder or NLS. **(e)** PiggyBac transposon construct schematic for stable integration of mGreenLantern-RBM20^P638L^ together with an inducible binder. **(f)** Quantification as in (d) for HEK293T cells modified with the construct in (e), upon induction of binder expression via doxycycline (500 ng/ml), and in comparison to a condition where mGreenLantern-RBM20^WT^ is expressed. Selected results of Bonferroni MCT after two-way ANOVA are indicated (\*\*\*\**p* < 0.0001; \*\*\**p* < 0.001; \*\**p* < 0.01; \**p* < 0.05; n.s. *p* > 0.05). **(g)** Relative ratio of a spliced and unspliced isoform of the RBM20 target IMMT in response to the induced expression of binder candidates, corresponding to (f). Selected results of Bonferroni MCT after two-way ANOVA are indicated (\*\*\*\**p* < 0.0001; n.s. *p* > 0.05). **(h)** Relative ratio of a spliced and unspliced isoform of *IMMT* in HEK293T cells that carry the construct in (e), in response to the doxycycline (Dox) induced expression of binder candidate #4 either covalently linked (XTEN) to a fluorescent marker or separated by a self-cleaving peptide (P2A) instead, in comparison to RBM20^WT^ expression. Selected results of Bonferroni MCT after one-way ANOVA are indicated (\*\**p* < 0.01; \**p* < 0.05). The Δ symbol indicates the absence of the binder or NLS.

To more closely reflect physiological expression levels, the binders were stably integrated alongside a constitutively expressed RBM20^P638L^ in HEK293T cells and put under doxycycline-controlled promoter (**Fig. 1e**). In this context, a three-helix bundle-forming 100 amino acid long binder clearly emerged as the most potent candidate (binder #4, **Fig. 1f**). Importantly, only this candidate also significantly restored *IMMT* splice isoform ratios in RBM20 RS-domain variant cells upon doxycycline induction (**Fig. 1g**). Although *IMMT* isoform ratios did not reach levels seen in cells expressing wild-type RBM20, splicing restoration was further improved by decoupling the fluorescent tag from the binder via a self-cleaving P2A peptide fusion (**Fig. 1h**). This finding suggests that the permanent attachment of the binder to the L-rich domain, beyond nuclear import, impairs the native splicing efficiency of RBM20.

We next evaluated the selected top-scoring 100 amino acid long binder fused to an NLS in human iPSC-derived cardiomyocytes (iPSC-CMs) homozygous for the pathogenic R634Q RBM20 variant^22^. We generated iPSCs with stable integration of the binder under a dox-inducible promoter and differentiated them into iPSC-CMs (**Fig. 2a)**. We observed substantial nuclear relocalization of RBM20-R634Q and clearance of cytoplasmic granules after inducing binder expression in iPSC-CMs (**Fig. 2b, c**). Relocalized RBM20 also formed nuclear splicing foci, resembling the localization pattern seen in wild-type (WT) cells (**Fig. 2b**). Similar to HEK293T, binder expression only partially restored RBM20-dependent splicing patterns also in iPSC-CMs expressing a mislocalizing pathogenic RBM20 variant (**Fig. 2d)**. Notably, WT cells clearly showed that binder expression itself affected native splice function of RBM20, presumably caused by long-lasting binding to RBM20 even after nuclear transport (**Fig. 2d-g, Extended Data Fig. 1**). However, transcriptomic profiling revealed that global gene expression of mutant iPSC-CMs shifted more toward WT-like profiles upon binder expression **(Fig. 2f)**. A focused analysis of exons whose splicing was rescued or improved after relocalization revealed an exon-specific pattern: for most prominent RBM20 targets, splicing was restored or improved for only a subset of exons, while other exons within the same target showed no rescue (**Fig. 2g**). In line with partial rescue of *TTN* mRNA splicing, mass spectrometry confirmed a consistent decrease in TTN peptides corresponding to the disease associated N2A segment in binder-treated cells (**Extended Data Fig. 2)**. Taken together, these results show that binder expression restored RBM20’s nuclear localization across all RS-domain mutations tested, whereas alternative splicing was only partially rescued.

**Figure 2:**
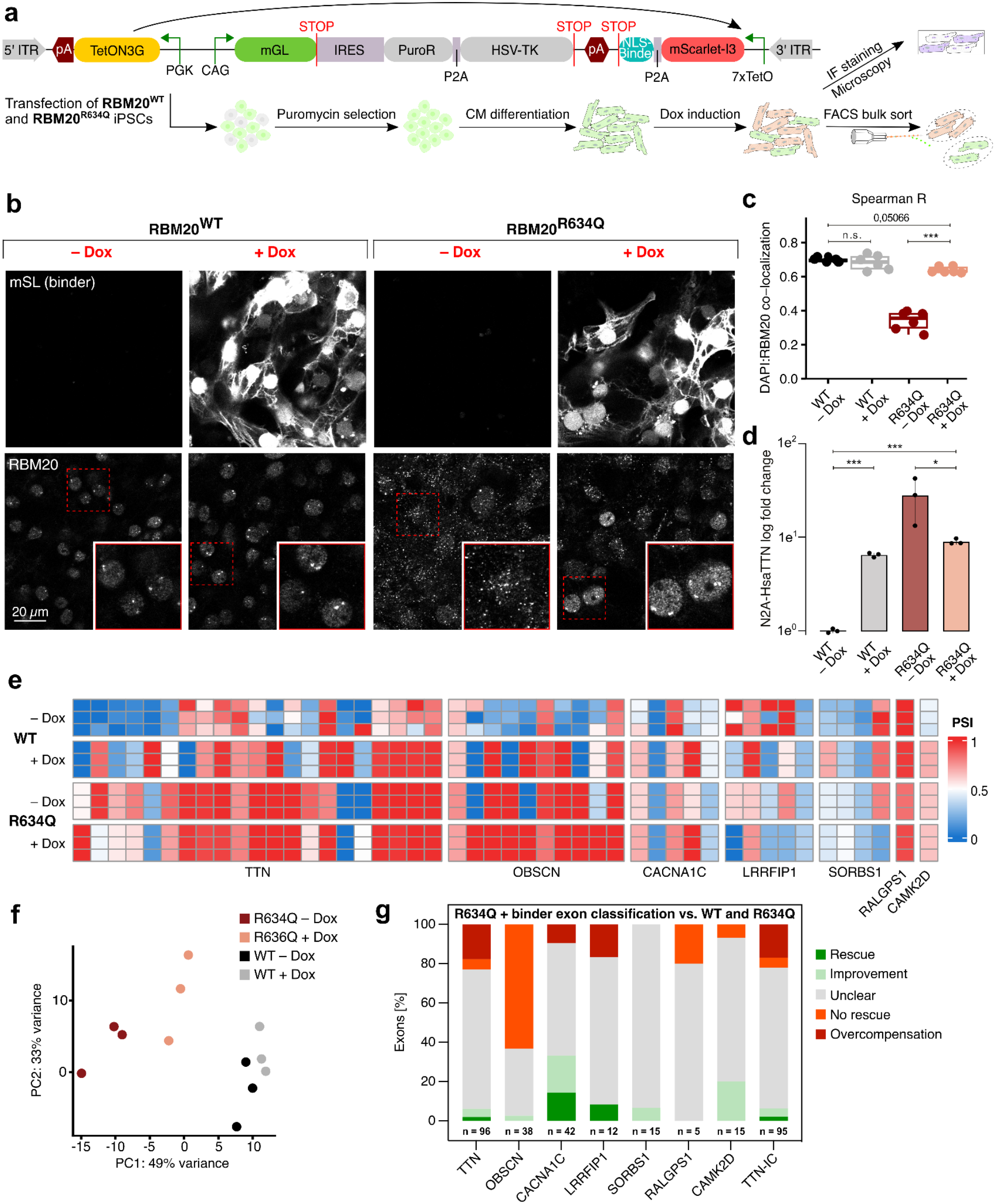
Binder expression in iPSC-derived cardiomyocytes restores pathogenic RBM20 variant localization and partially improves splicing function. **(a)** Schematic depicting the PiggyBac transposon construct for the stable integration of an inducible binder into iPSCs, and their subsequent CM differentiation, induction, and analysis. Generated cell lines were selected with 1 µg/ml puromycin for 14 days prior to differentiation. 3 days after the completion of the 7-day differentiation protocol, cells were both re-seeded into microscopy slides and induced with 500 ng/ml doxycycline for 3 days prior to fixation, and induced with 500 ng/ml doxycycline for 10 days prior to bulk sorting and downstream analysis. **(b)** Confocal microscopy of RBM20-stained tissue slides 3 days after induction of binder expression in RBM20-WT and RBM20-R634Q iPSC-derived cardiomyocytes. mScarlet (mSL) indicates expression of the binder. Arrows highlight nuclear RBM20 speckles. **(c)** Quantification of RBM20-containing granule numbers per genotype in (b), 1-way ANOVA with Tukey’s post test (n.s. - not significant, *** - p < 0.001). **(d)** RBM20 splicing activity in iPSC-derived CMs was assessed by measuring the transcript levels of the TTN N2A isoform via RT-qPCR after bulk-sorting respective cell populations. Selected results of Bonferroni multiple comparisons test (MCT) after two-way ANOVA are indicated (\*\*\**p* < 0.001; \**p* < 0.05). **(e)** PSI splicing plot and **(f)** PCA of global gene expression from RNA-seq data of iPSC-CMs expressing RBM20 WT or R634Q +/- dox-induced binder expression. **(g)** The distribution of splicing rescue status classifications into mutually exclusive categories for exons across seven RBM20-affected genes, calculated through three two-sided Welch’s t-tests (‘R634Q vs WT’ for disease effect, R634Q + Dox’ vs R634Q for treatment effect relative to disease, and ‘R634Q + Dox vs WT’ for recovery to wild-type); see *Methods* for further details.

### Early binder treatment rescues DCM in young mice

We next tested the NLS-tagged binder without a fluorescent label in homozygous RBM20^R636Q/R636Q^ mice (human ortholog: R634Q). We used a muscle-specific AAV serotype (AAVMYO^23^) combined with a cardiomyocyte-specific human *TNNT2* promoter^24^ (see supplemental materials) to achieve cardiomyocyte specificity. AAVs were injected intravenously into 4-week-old RBM20^WT/WT^ and RBM20^R636Q/R636Q^ mice and analyzed subsequently 12 weeks post-injection (**Fig. 3a**). We chose RBM20^R636Q/R636Q^ mice, the most severe RBM20-DCM model available, to assess binder performance in the most stringent disease condition^23^. In agreement with the *in cellulo* tests, we observed full clearance of RBM20 granules and nuclear relocalization upon AAVMYO-mediated NLS-tagged binder expression *in vivo* (**Fig. 3b,c**). We performed echocardiography to assess cardiac function and observed complete restoration of left ventricular ejection fraction (EF) as early as 4 weeks post injection, which persisted throughout the 3 months of monitoring (**Fig. 3d**). This EF rescue was accompanied by a clear reduction of left ventricular diameter and volume at diastole, indicating cardiac remodeling (**Fig. 3e**). Importantly, RBM20 binder overexpression did not significantly alter cardiac function or morphology of WT mice (**Fig. 3d,e**) nor gene expression of *Rbm20* itself across all conditions (in both genotypes, **Extended Data Fig. 3a**). Although the alternative splicing function of RBM20-WT was reduced upon binder expression, binder-relocalized RBM20-R636Q notably regained its splicing functionality for single tested *Ttn* exons, as observed before *in cellulo* (**Fig. 3f**). This suggests that, within 3 months of monitoring, it is possible to achieve a clear and sustainable cardiac functional rescue via binder-induced RBM20 nuclear localization, even with only partial splicing restoration (**Fig. 3f, Extended Data Fig. 3a**). We further assessed RBM20 splicing activity of binder-treated mice transcriptome-wide, and observed that many of the known splicing targets of RBM20 were mis-spliced after binder expression in both RBM20^WT/WT^ and RBM20^R636Q/R636Q^ mice (**Fig. 4a**). Importantly, these alterations in splicing had no significant effect on cardiac morphology, function or survival of WT mice within the 3 months study (**Fig. 3d,e, Extended Data Fig. 3b**). However, the fact that RBM20 knock-out mouse models have shown a mild DCM phenotype indicates that complete loss-of-splicing is linked to the disease when RBM20 is fully absent^15,25^.

**Figure 3:**
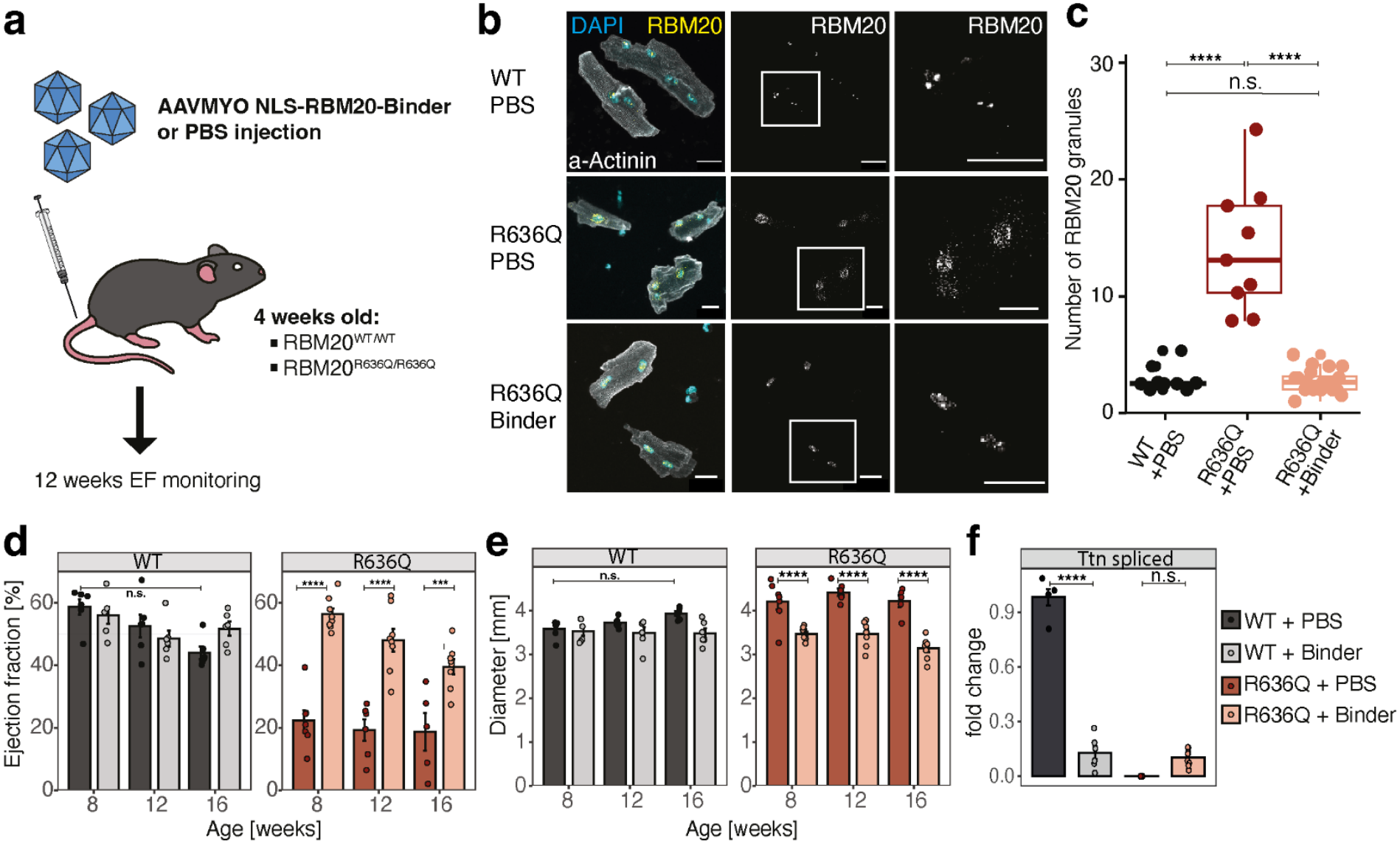
NLS-RBM20-binder expression *in vivo* rescues the RBM20-DCM cardiac phenotype in juvenile mice. **(a)** Schematic representation of the experiment. **(b)** Microscopy images of isolated primary cardiomyocytes from RBM20-R636Q mice treated at 4 weeks of age with either AAVMYO NLS-RBM20 binder or PBS (vehicle control) and imaged 12 weeks later. Scale bar = 50 µm. **(c)** Quantification of RBM20-containing granule numbers shown in (b) per genotype. **(d)** Ejection fraction (EF) time course, and **(e)** cardiac diastolic diameter of juvenile mice shown in (b). Calculated based on echocardiography data, *n* = 5-6 mice per group. **(f)** qPCR analysis of spliced Ttn isoforms expression in the left ventricle (LV) of juvenile mice, shown in (b), 3 months post-treatment. Data are normalized to *Gapdh* and displayed as fold change versus one of the RBM20-WT Ctr mice. n = 5-6 mice per group. 1-way ANOVA with 2-tailed Tukey’s HSD test was used for quantifying statistical significance in all panels. *P<0.05, **P<0.01, ***P<0.001, ****P<0.0001.

**Figure 4:**
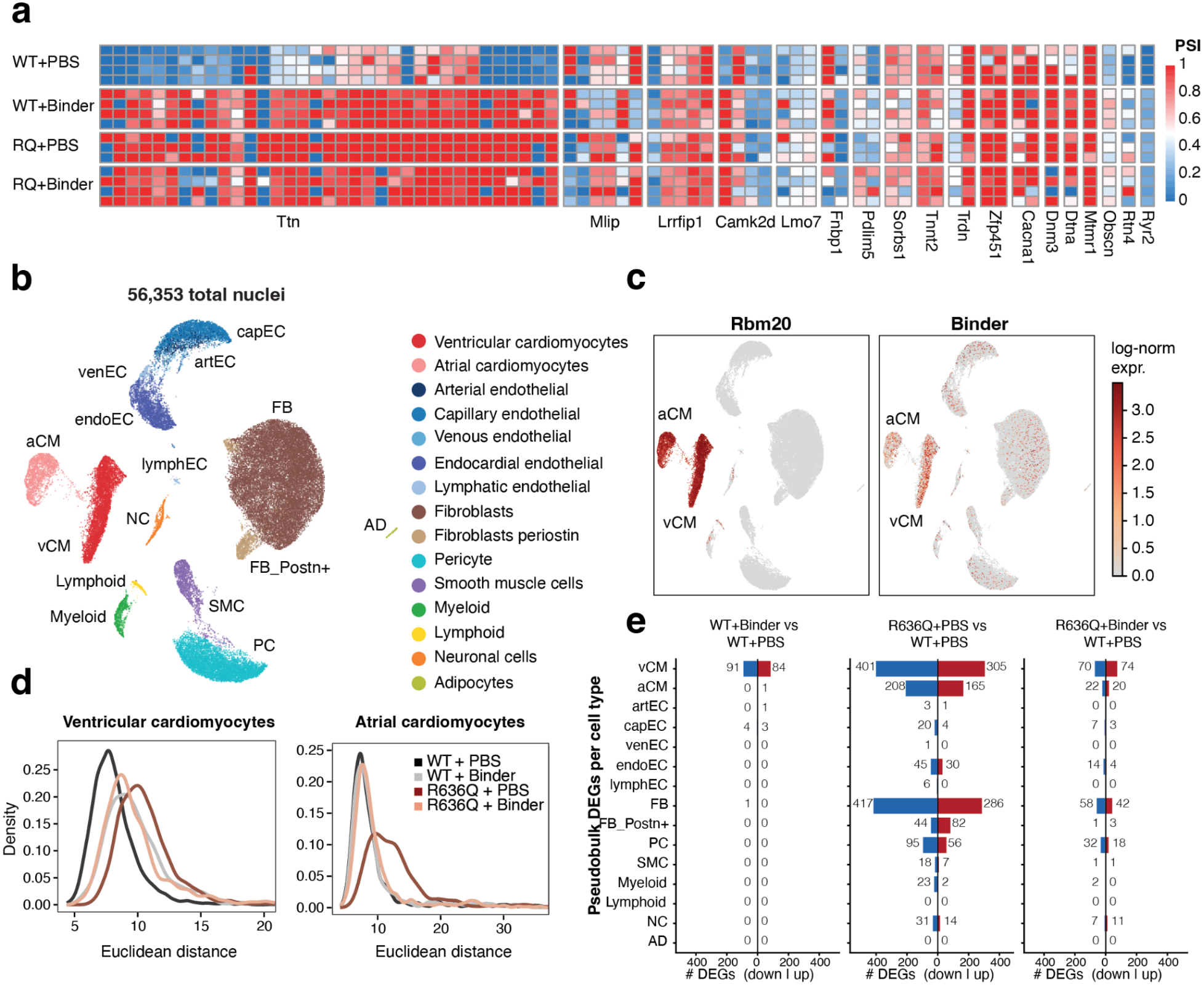
NLS-RBM20-binder overexpression *in vivo* alternates gene expression in ventricular cardiomyocytes towards a healthy state. (**a)** Percentage of spliced-in (PSI) values for alternative splicing events of main RBM20 targets in mice injected at 4 weeks of age, 3 months post-treatment, n = 3-4 mice per group. Positive PSI values (red) indicate that a single exon was included in the transcript isoform, negative values (blue) indicate that the exon was excluded. **(b)** UMAP of 56,353 nuclei from 10 hearts (WT+PBS n = 2, WT+Binder n = 2, R636Q+PBS n = 3, R636Q+Binder n = 3), mice were injected at 4 weeks of age, 3 months post-treatmen. (**c**) *Rbm20* and Binder expression highlighted in the UMAP shown in (b). (**d**) Per-nucleus Euclidean distance to the WT+PBS centroids, computed in a cell-type-specific principal-component space, for ventricular (left) and atrial (right) cardiomyocytes. Per-mouse median distances were compared with WT+PBS by t-tests from a one-way linear model (BH-adjusted across cell types). vCM: WT+Binder +17% (FDR = 7.8 × 10⁻³), R636Q+PBS +31% (FDR = 1.6 × 10⁻⁴), R636Q+Binder +14.5% (FDR = 0.012). aCM: R636Q+PBS +49% (FDR = 9.9 × 10⁻³); all other comparisons n.s. (**e**) Pseudobulk DEGs per cell type for each condition versus WT+PBS (one pseudobulk per mouse, ∼ sex + condition; padj < 0.05, | log2FC| > 0.5, down-regulated (blue, left) and up-regulated (red, right).

To assess the impact of binder expression on different cardiac cell types, we performed single-nucleus RNA sequencing (snRNA-seq) of binder-injected and PBS-injected mouse hearts. We analysed over 56,000 single nuclei and assigned them to 15 major cell types (**Fig. 4b, Extended Data Fig. 3c**). As expected, the binder was most specifically expressed in the cardiomyocyte clusters, which also expressed RBM20 itself (**Fig. 4c, Extended Data Fig. 3d,e**). AAVMYO reached cardiomyocytes equally well in both RBM20^WT/WT^ and RBM20^R636Q/R636Q^ mouse hearts (**Extended Data Fig. 3e**) with an average of 42% of ventricular cardiomyocyte nuclei and 25% of atrial cardiomyocyte nuclei expressing the binder. To assess overall shifts in gene expression profiles across all major cell types, we computed euclidean distances to the geometric center of the RBM20^WT/WT^+PBS profile. Per-mouse median distances to RBM20^WT/W^ were significantly increased in both ventricular (vCM) and atrial (aCM) cardiomyocytes of PBS-injected RBM20^R636Q/R636Q^ mice. Among non-myocytes only Postn^+^ fibroblasts showed a significant change between RBM20^WT/W^ and RBM20^R636Q/R636Q^ (**Fig. 4d, Extended Data Fig. 3f**). Binder expression attenuated this shift in RBM20^R636Q/R636Q^ mice, to non-significance in aCM and partially in vCM, which remained significantly displaced from PBS-injected RBM20^WT/WT^ mice ( **Fig. 4d** and **Extended Data Fig. 3f**). In WT mice, binder expression itself displaced vCM from the PBS-injected state while leaving aCM and other cell types unaffected (**Fig. 4e** and **Extended Data Fig. 3f**). Importantly, the degree of transcriptional rescue upon binder treatment of RBM20^R636Q/R636Q^ mice was similar to previously published adenine base-editor-treated RBM20-DCM mice, indicating that the relocalization as well as gene-editing can rescue RBM20-DCM to a similar extent^23^,. Sublustering of vCMs identified six states, with two of them (vCM3 and vCM6) significantly enriched in PBS-injected RBM20^R636Q/R636Q^ mice relative to PBS-injected WT mice (**Extended Data Fig. 3g**). Notably, both vCM3 and vCM6 states were reduced in binder-injected RBM20^R636Q/R636Q^mice to intermediate levels not significantly different from PBS-injected RBM20^WT/WT^ mice (**Extended Data Fig. 3g**). In contrast, binder expression in RBM20^WT/WT^mice shifted vCM3 towards the same intermediate proportion, so that both binder-injected groups converged on comparable state distributions irrespective of genotype (**Extended Data Fig. 3g**), fitting to the *in vitro* observation of impaired RBM20-dependent splice behavior and emerging transcriptional shifts towards disease state in healthy hearts. Overall, binder-treated vCMs and aCMs of DCM mice displayed a clear shift in gene expression profiles towards those seen in phenotypically healthy WT mice.

Pseudobulk differential expression identified 706 genes separating PBS-injected RBM20^R636Q/R636Q^ from RBM20^WT/WT^ vCMs and 373 in aCMs. After binder treatment this difference fell to 144 genes in vCM and 42 in aCM (**Fig. 4e**), with 583 of the 706 vCM genes (83%) no longer significantly different from PBS-injected WT (**Fig. 4e, Extended Data Fig. 3h-j**). In WT mice, binder treatment changed 175 vCM genes (84 up, 91 down), 124 of which were also differentially expressed in PBS-injected RBM20^R636Q/R636Q^ in the same direction (**Fig. 4e, Extended Data Fig. 3h-j**), indicating that binder expression in healthy hearts shifts the ventricular cardiomyocyte transcriptome along the disease trajectory rather than along an unrelated axis. Among the vCM genes reverted in RBM20^R636Q/R636Q^, the strongest were *Myh7b* and *Hopx* which were most strongly downregulated in PBS treated RBM20^R636Q/R636Q^ (**Extended Data Fig. 3j)**. Overall, the mutant-specific reverted vCM genes were enriched for regulation of heart contraction and circulatory system process, in line with the observed restoration of the heart function.

Outside the cardiomyocytes, the majority of differentially expressed genes compared to RBM20^WT/WT^ mice were detected in fibroblasts (FBs), which carried 703 differentially expressed genes (more than vCMs) in PBS-injected RBM20^R636Q/R636Q^ mice (**Fig. 4e**) enriched for extracellular structure organisation, collagen fibril organisation, cell-matrix adhesion and sterol biosynthesis. Binder treatment of RBM20^R636Q/R636Q^ mice reduced this to 100 differentially expressed genes (86% fewer), 97 of which remained part of the PBS-mutant signature (**Fig. 4e)**. Comparable reductions upon binder treatment of RBM20^R636Q/R636Q^ mice were observed in *Postn*⁺ fibroblasts, pericytes, endocardial endothelial cells, and other cell types (**Fig. 4e**), suggesting broad multicellular remodelling towards a healthy state. Strikingly, none of these populations responded to binder expression in RBM20^WT/WT^ mice, where only nine genes in total reached significance across all thirteen non-myocyte populations (**Fig. 4e**).

These data indicate that binder expression shifts the transcriptional signature of RBM20^WT/WT^ ventricular cardiomyocytes towards the disease state, while in RBM20^R636Q/R636Q^ mice it largely attenuates disease-associated transcriptional changes across all affected cell types, extending beyond cardiomyocytes to fibroblasts, pericytes and other non-myocyte populations, supporting an overall heart remodelling toward a healthier state. All together, the binder-mediated RBM20-R636Q relocalization rescues the disease phenotype *in vivo*.

### Binder treatment reverses advanced DCM in adult mice

To assess whether the binder can also be applied at a later time point and at a further progressed disease stage, we tested binder expression in adult mice (6 months of age). This starting point in mice corresponds to approximately 30 years of age in humans, and resembles the time when the majority of patients are diagnosed with RBM20-DCM^7^. We used a double dose of the binder to compensate for the weight differences, and included RBM20^WT/WT^, RBM20^R636Q/R636Q^, and RBM20^P635L/P635L^ mice (**Fig. 5a**). Again, RBM20 binder overexpression did not significantly affect cardiac function of WT mice, but led to an almost full restoration of ejection fraction in both DCM mouse models as early as 4 weeks post injection, which remained stable until the end of the 3-month observation period (**Fig. 5b**). Remarkably, adult RBM20^R636Q/R636Q^ and RBM20^P635L/P635L^ mice responded to binder expression with a reduced heart dilation, and did not display further morphological abnormalities in size or shape compared to WT hearts (**Fig. 5c**), suggesting reversal of heart dilation even in the absence of a full RBM20 splicing rescue. Binder treatment clearly reduced overall mortality of adult mice within the 3-month observation period, with no increase in mortality of WT mice (**Fig. 5d**). Thus, these data demonstrate that binder-mediated nuclear relocalization of RBM20 from cytoplasmic granules can rescue and reverse the disease phenotype even when administered at an advanced stage of heart failure.

**Figure 5:**
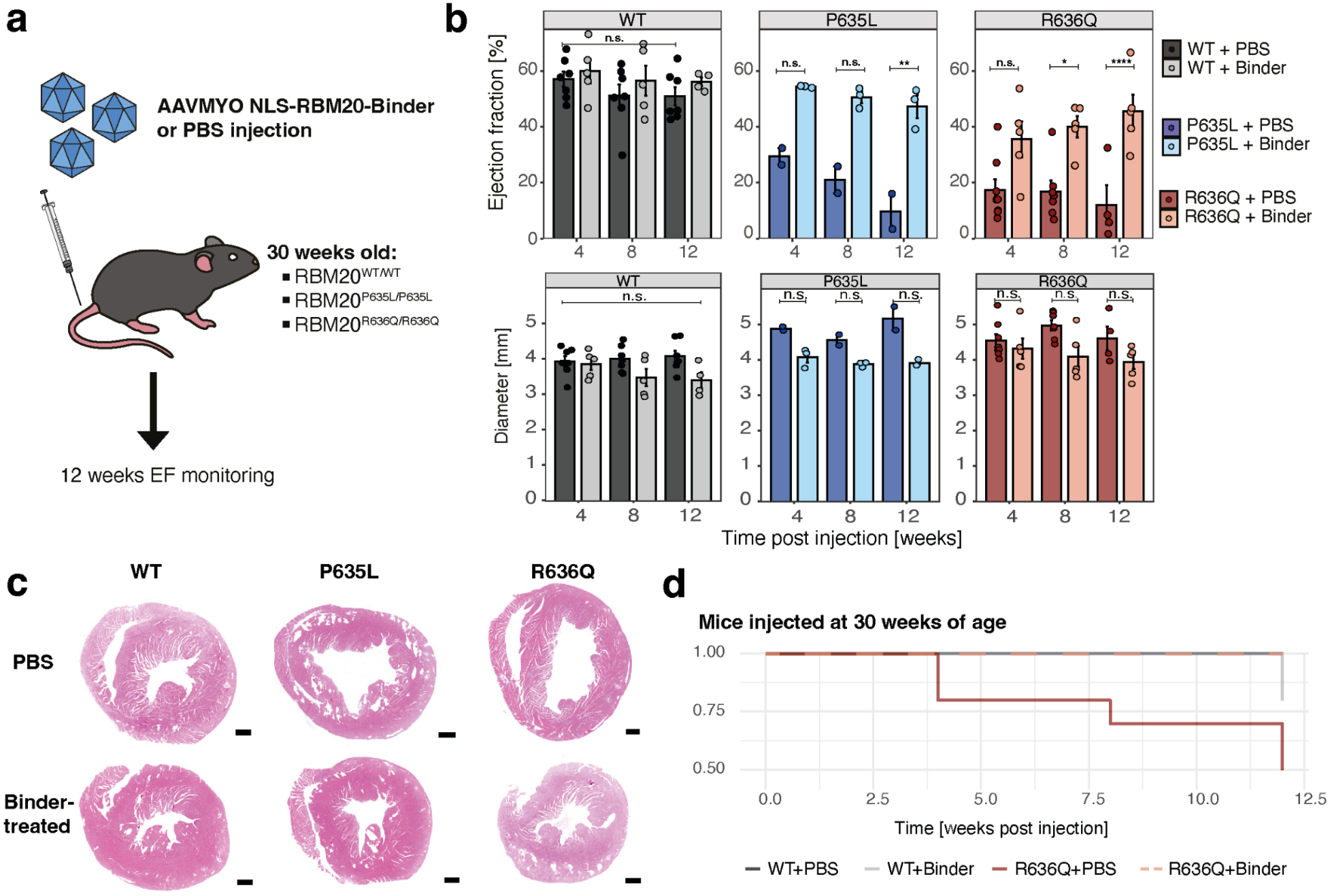
NLS-RBM20-binder expression *in vivo* rescues the RBM20-DCM cardiac phenotype in adult mice. **(a)** Schematic representation of the experiment. **(b)** (Top) Ejection fraction (EF) time course and (bottom) cardiac diastolic diameter of RBM20^WT/WT^, RBM20^P635L/P635L^, and RBM20^R636Q/R636Q^ mice injected at 30 weeks of age with PBS or AAVMYO NLS-RBM20 binder. Calculated based on echocardiography data, *n* = 5-6 mice per group. **(c)** Heart morphology of adult mice, 3 months post-treatment. Scale bar = 500 µm. **(d)** Kaplan-Meier survival curves of the 4 tested groups for adult mice injected at 30 weeks. 1-way ANOVA with 2-tailed Tukey’s HSD test was used for quantifying statistical significance. *P<0.05, **P<0.01, ***P<0.001, ****P<0.0001.

## Discussion

Our study provides the first *in vivo* demonstration that a computationally designed binder can post-translationally restore the physiological localization of a pathogenic protein reducing cytoplasmic granules, thereby rescuing a genetic disorder. Although protein relocalization has been explored as a therapeutic concept *in vitro*, no prior study has achieved binder-mediated nuclear retargeting of an endogenous, unmodified disease protein from cytoplasmic granules *in vivo* in any disease context. Moreover, the *in vivo* data demonstrate that an endogenous, unmodified localization-deficient disease protein can be relocalized by a *de novo* designed binder in the heart to improve cardiac function after a single treatment. The NLS-tagged binder approach demonstrates several key advantages over previously investigated strategies. First, a binder treatment functions universally across all mislocalizing pathogenic RBM20 RS-domain variants without requiring mutation-specific optimizations. Second, it avoids potential off-target effects and challenges associated with genome modifications via gene editing to repair *RBM20* mutations. The same is true for alternative approaches like PROTACs^26^ (Proteolysis Targeting Chimeras) for targeted protein degradation or targeted relocalization via TRAMs^27^ (Targeted Relocalization-Activating Molecules). However, both strategies depend on a small molecule to facilitate the interaction, and TRAMs additionally require a genetic modification of the endogenous target protein. Third, our approach requires only a single treatment, instead of repeated high-dose administration for granule reduction via ASO treatments^13^ or the described small molecule approaches. Dose-dependent toxic side effects are already known for ASO treatments, including damaging effects on red blood cells and the liver^13^. Furthermore, our NLS-binder approach demonstrated superior efficacy compared to overexpression of the native RBM20 nuclear transport receptor TNPO3, especially for severely mislocalizing variants such as R636Q^5^. Together, these features support the translational potential of our binder-guided nuclear relocalization for DCM interventions beyond the standard clinical care^17, 18^.

A notable finding of this study is that RBM20 relocalization reversed cardiac dysfunction in adult mice at an advanced disease state. The presented data extend the therapeutic concept for RBM20 cardiomyopathy beyond prevention and suggest that post-symptomatic intervention may still provide substantial benefits for advanced DCM patients. More broadly, our study supports the idea that cytoplasmic RBM20 granules are a major driver of the DCM pathogenicity^13^. Strikingly, phenotypic rescue occurred despite only a mild restoration of the global RBM20 splicing program. This supports a threshold model for DCM in which a mild correction of a restricted set of dominant pathogenic functions is sufficient to produce substantial physiological benefits. This finding is analogous to clinical studies in muscular dystrophy treatments, which showed that rescuing a fraction of a functional protein is sufficient to significantly improve the patients’ lives and halt disease progression^28^. However, several of the known RBM20 splicing targets (e.g. *CAMK2D* or *RYR2*) support the view that mis-splicing of these genes could contribute to the development of arrhythmia, which was not tested in this study. In arrhythmogenic DCM, improving ventricular function alone may not be enough, as the risk of life-threatening ventricular arrhythmias can still be high even with mild systolic dysfunction.

Here we propose a model in which dissolution of cytosolic RBM20 granules, restoration of RBM20’s nuclear localization, and partial normalization of a subset of critical splice events together drive functional recovery. The incomplete recovery of splicing activity also highlights an important engineering opportunity. One possible explanation is that binder engagement partially constrains RBM20 function through steric effects on neighboring functional regions, including the L-rich region. Future optimization of epitope selection, linker architecture, binder affinity, and dissociation kinetics may therefore improve the balance between efficient nuclear retargeting and preservation of full splicing activity.

One important limitation is that the present study was performed in mouse DCM models for only 3 months, which do not fully capture the timescale, heterogeneity, and severity of human RBM20 cardiomyopathy. To advance protein relocalization from a conceptual framework toward a therapeutically relevant modality, long-term safety of persistent binder expression, including potential immunogenicity, off-target interactions, and unintended perturbation of wild-type RBM20 biology, remains to be established. The final translation to patients will require clinically scalable cardiac delivery, definition of therapeutic dose windows, and demonstration of durability and safety in large-animal models. Future work should therefore focus on improving delivery and clinical deployability, including development of non-viral or redosable delivery strategies such as lipid nanoparticles or virus-like particles, identification of biomarkers to guide treatment initiation and monitor pharmacodynamic response, and evaluation of long-term efficacy and safety in large-animal models that more faithfully recapitulate human disease progression.

Beyond RBM20 cardiomyopathy, the modular architecture of our approach by computationally designing a binder fused to a localization signal establishes a mutation-agnostic therapeutic framework for diseases driven by protein mislocalization and aberrant phase separation. Pathogenic cytoplasmic aggregation of RNA-binding proteins, including TDP-43 and FUS in amyotrophic lateral sclerosis (ALS) and frontotemporal dementia, shares the core pathomechanism addressed here: toxic gain-of-function through mislocalization of a protein that retains intrinsic activity once returned to the appropriate compartment^29^. Nuclear-import receptors have already been shown to reverse aberrant phase transitions of such proteins *in vitro*, yet a designed binder that achieves granule dissolution and functional relocalization *in vivo* has not been demonstrated until now. Our results therefore provide the first proof-of-concept, which allows us to extend the relocalization paradigm from the cardiovascular system to the broader landscape of proteinopathies.

## Acknowledgements

This work was supported by the European Innovation Council under Grant Agreement No. 101115574 (to LMS and GGW). The authors thank the European Molecular Biology Laboratory (EMBL) Laboratory Animal Resources for maintenance of the mouse lines and support, particularly Frank Diego Montoya Castillo and Alessandro Grassi for performing mouse injections, organ harvesting, and support, and the head of EMBL Laboratory Animal Resources, Ernesto de la Cueva, for help with experimental planning; the EMBL Genomics Core Facility for next-generation sequencing services; and the EMBL Advanced Light Microscopy Facility for support. The authors thank the Flow Cytometry Core Facility at Helmholtz Munich for technical support. The authors thank Moritz Haffner for support with image quantification.

## Author contributions

KF, JK, LMS, DJJT, JG, GGW designed the study. KF, JK, DJJT, JG, NA, LS, FW, MB performed experiments. MvdH and LK performed and analyzed all echocardiographies. LS and XL performed the heart morphology and fibrosis analysis. KR and CK made all AAV productions with input from DG. JK performed imaging and image analysis of isolated primary mouse cardiomyocytes. LBMK performed all mouse genotyping PCRs. KF, JK, DJJT, JG, CAG, FW analyzed the data; CAG and MG analyzed bulk RNA-sequencing, and JK analyzed snRNA-sequencing data. PEG, LR, DJJT, JG generated and analyzed the proteomics data. All authors provided expert guidance and feedback on analysis and results. KF, JK, wrote the manuscript with input and feedback from all authors.

## Competing interests

LMS is a cofounder and shareholder of Sophia Genetics, Recombia Biosciences, and LevitasBio. JK, KF, and LMS filed an invention disclosure describing TNPO3 and restoring nuclear localization of RBM20 (WO2024189038A1, filed March 15, 2023). JK, KF, JG, NA, DJJT, GGW and LMS filed an additional invention disclosure describing the here presented binder as an alternative way to import RBM20 to the nucleus in young and adult mice (US provisional patent application 63/906,830, filed October 28, 2025).

---

**Extended Data Fig. 1:**
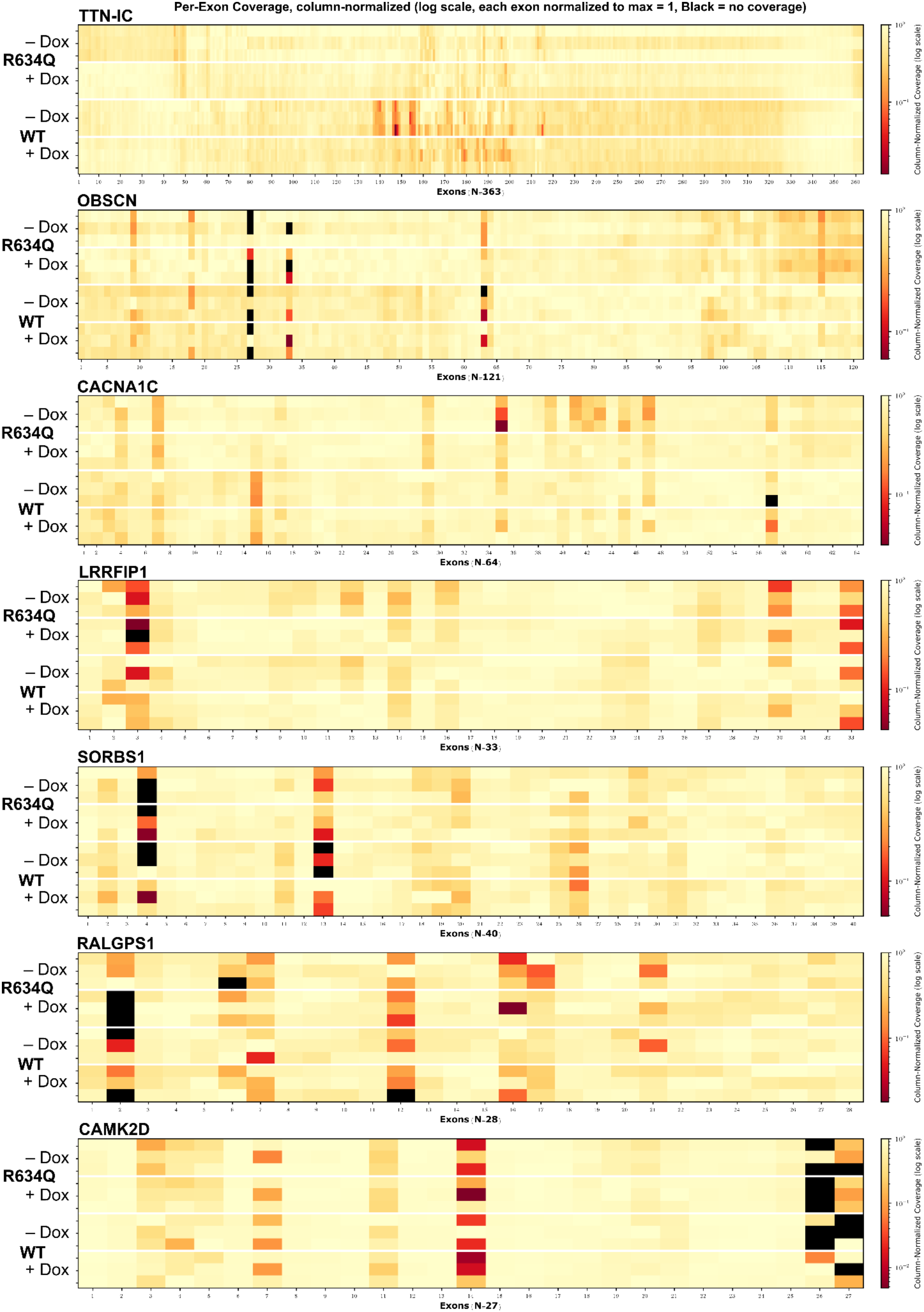
Normalized RNA sequencing coverage across all annotated exons of eight RBM20-related genes in human induced pluripotent stem cell-derived cardiomyocytes (iPSC-CMs). Samples represent four experimental conditions: (1) – Dox, R634Q (disease variant without binder expression, n=3), (2) + Dox, R634Q (disease variant with binder expression, n=3), (3) – Dox, WT (wild-type control without binder expression, n=3), and (4) + Dox, WT (wild-type with binder expression, n=3). Each gene (TTN, OBSCN, CACNA1C, LRRFIP1, SORBS1, RALGPS1, and CAMK2D) is displayed in a column-normalized log scale. For TTN specifically, TTN-IC reflects the inferred complete isoform. Normalization was performed by dividing each sample’s per-exon coverage by the total coverage across all exons for that sample, highlighting relative exon expression levels. Column normalization additionally scales each exon independently to its maximum value across all samples, emphasizing condition-specific differences at individual exons. Meta-isoforms were constructed by merging all annotated exons per gene from the GRCh38.108 GTF annotation (Ensembl release 108), representing the union of all possible exonic sequences. Black regions indicate zero coverage (no detected reads). X-axis tick labels indicate exon numbers (5’ to 3’ direction). Coverage data were extracted from position-level depth files.

**Extended Data Fig. 2:**
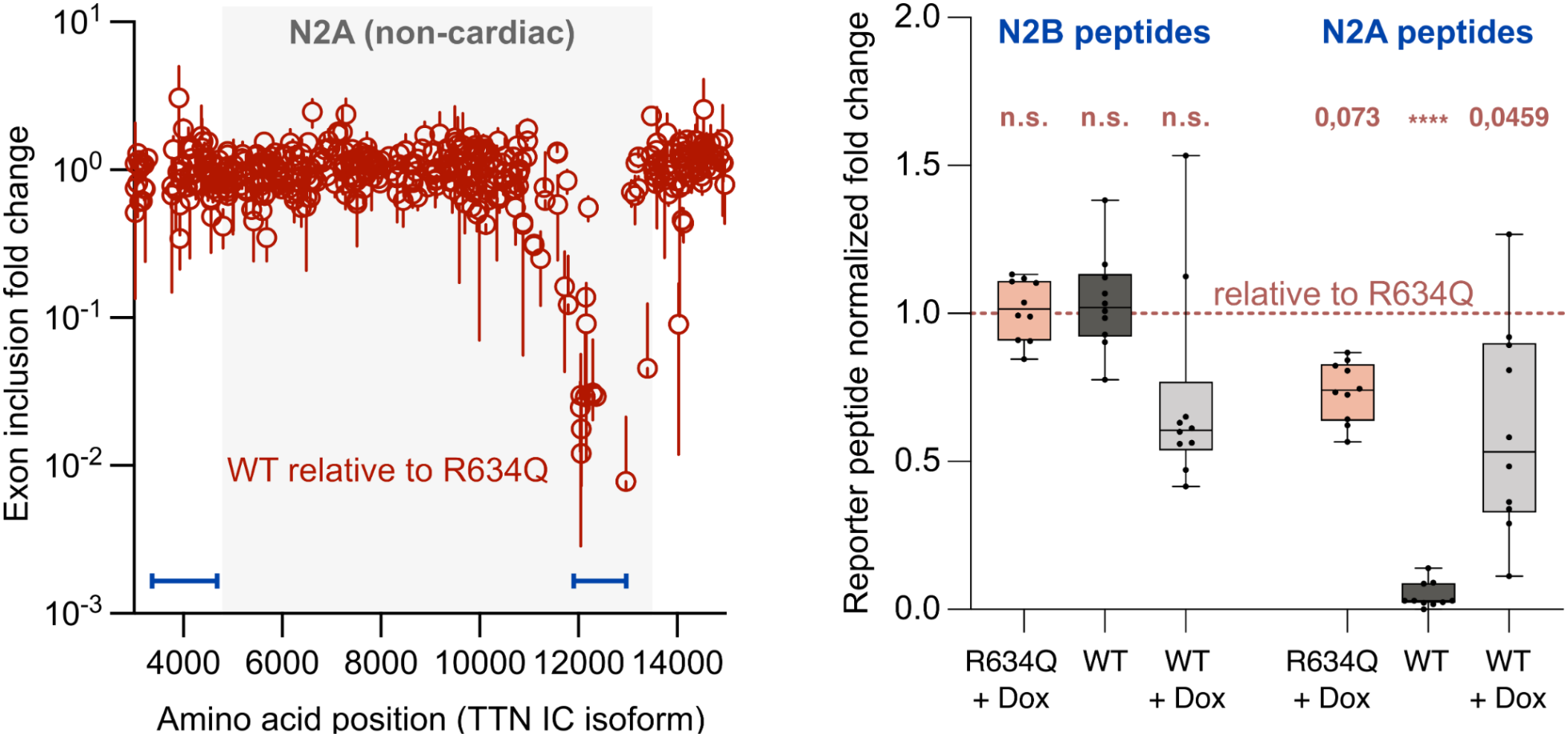
Analysis of RBM20 splice function via peptide sequencing. Left panel: TTN exon inclusion fold change based on peptide abundance of RBM20-R634Q iPSC-CMs over WT across the TTN-IC reference isoform, obtained via mass spectrometry. Right panel: Normalized intensities of constitutive N2B and non-cardiac specific N2A element reporter peptides, from areas highlighted in the left panel. Results of Dunn’s multiple comparisons test (MCT) after a Friedmans test for N2B and N2A respectively are indicated (\*\*\*\**p* < 0.0001; \**p* < 0.05; n.s. *p* > 0.05).

**Extended Data Fig. 3:**
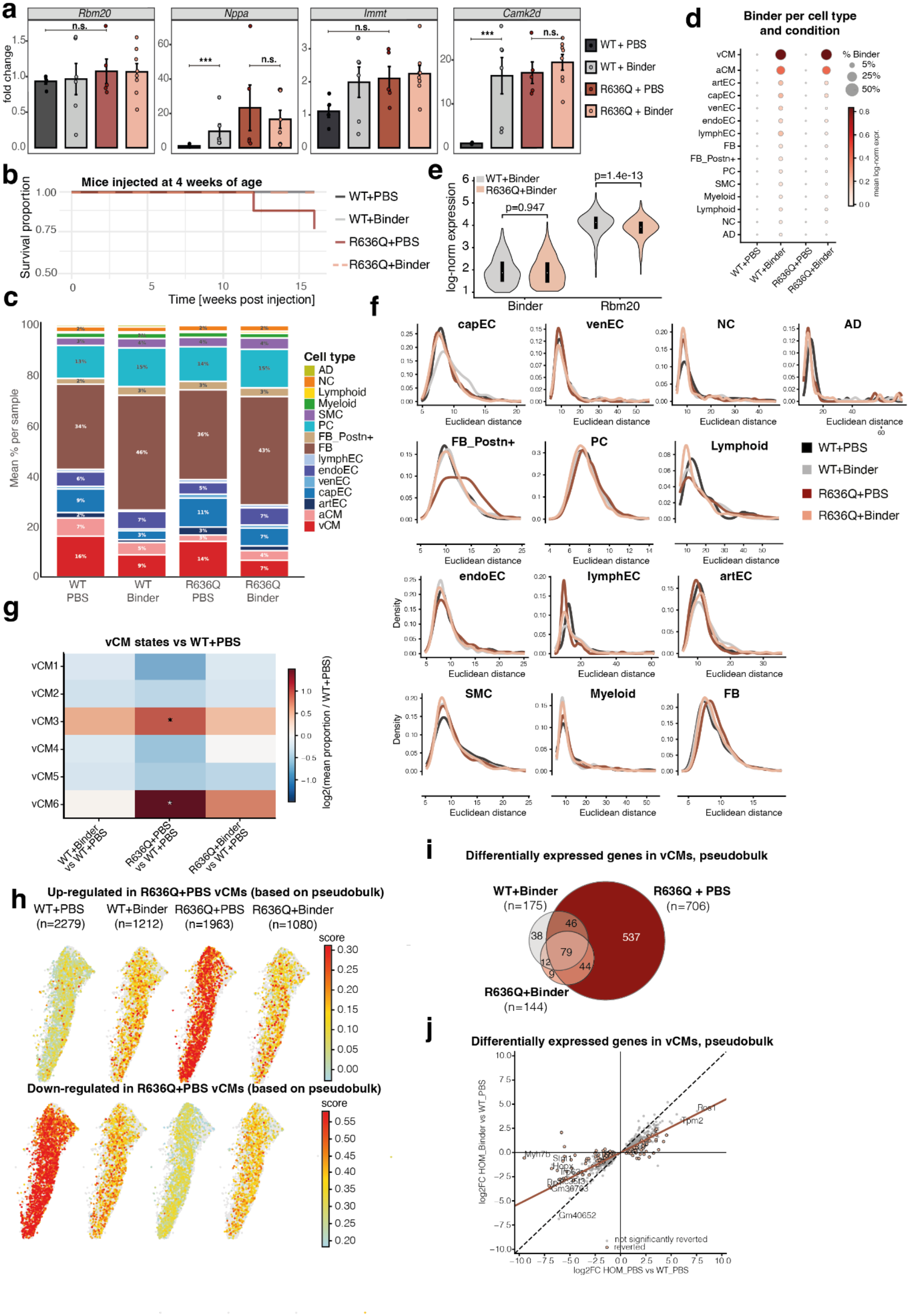
NLS-RBM20-binder overexpression effects in RBM20-DCM mice. **(a)** qPCR analysis of *Rbm20*, *Nppa*, spliced *Immt* isoform, and spliced *Camk2d* isoform expression in the LV of RBM20^WT/WT^ and RBM20^R636Q/R636Q^ mice injected at 4 weeks of age with either PBS or AAVMYO NLS-RBM20 binder, 3 months post-treatment. Data are normalized to *Gapdh* and displayed as fold change versus one of the RBM20-WT Ctr mice. N = 5 - 6 mice per group. **(b)** Kaplan-Meier survival curves of the 4 tested groups for juvenile mice injected at 4 weeks. **(c)** Cell-type composition per condition, shown as the mean percentage of nuclei per mouse. No cell type differed significantly in abundance from WT+PBS ( FDR > 0.05). **(d)** Log-normalised expression of the binder transcript and *Rbm20* in binder-expressing ventricular cardiomyocytes of the two treated groups. *P*, two-sided Wilcoxon rank-sum test. Binder levels are equivalent between genotypes, whereas *Rbm20* is lower in R636Q. **(e)** Binder detection per cell type and condition. Dot size, percentage of nuclei with ≥ 1 binder UMI; colour, mean log-normalised expression. Binder is absent from all PBS-injected samples. (**f)** Per-nucleus Euclidean distance to the WT+PBS centroids for the remaining 13 cell types, as in Fig. 4e. Only Postn⁺ fibroblasts in R636Q+PBS differed significantly from WT+PBS (+20%, FDR = 0.030). **(g)** Relative abundance of the six vCM states per condition, as log2 of the mean per-mouse proportion over that in WT+PBS. Asterisks, FDR < 0.05 (Scanpro/propeller). (**h**) Per-nucleus scores for the genes up-regulated (top) and down-regulated (bottom) in R636Q+PBS vCM, projected on the vCM embedding and split by condition. *n*, vCM nuclei per condition. **(i)** Venn diagram of vCM pseudobulk differentially expressed genes (adjusted *P* < 0.05, |log2FC| > 0.5) for each condition versus WT+PBS. Per-nucleus scores for the genes up-regulated (top) and down-regulated (bottom) in R636Q+PBS vCM, projected on the vCM embedding and split by condition. *n*, vCM nuclei per condition. **(j)** Log2 fold change in R636Q+Binder versus WT+PBS plotted against that in R636Q+PBS versus WT+PBS, for the 706 genes differentially expressed in R636Q+PBS vCM. Dashed line, identity (no correction); solid line, regression through the origin (slope = 0.53). Coloured points, genes significantly reverted in the direct R636Q+Binder versus R636Q+PBS comparison (n = 130).

## Supplementary materials

## Material and methods

### Binder design for L-rich target region

Binder candidates with a length of 100 residues were generated with RFdiffusion^1^ and proteinMPNN^2^, with the L-rich domain from aa 75–144 as input sequence as binding interface input. The following target sequence of the L-rich domain was used for the binder design: “LLPSPASLQLAQLQAQLTLHRLKLAQTAVTNNTAAATVLNQVLSKVAMSQPLFNQL” without defined hotspots. Putative candidate structures and their binding modes to RBM20 were cross-validated with AlphaFold2^3^ and manually selected based on plausible binding pose and pLDDT, ipTM, and iPAE scores.

### Molecular cloning and DNA analysis

#### Genetic constructs

To generate HEK293T cell lines that heterologously express fluorescently tagged RBM20, RBM20 was encoded on a PiggyBac transposon vector together with antibiotic selection markers. For transient plasmid transfection experiments on those cell lines, binder candidate sequences (tagged with a nuclear localization signal) were cloned into a plasmid backbone with a CAG promoter and a bGH polyadenylation signal. For experiments with inducible binder expression, the RBM20-containing PiggyBac vectors were modified to also include TRE3G-driven binder expression TetON3G transactivator expression (see **Fig. 1f**, **Fig. 2a**). Fluorescent markers were included via fusion or co-expression, depending on the requirements of respective experimental designs.

For *in vivo* experiments, the binder coding sequence was cloned into a self-complementary AAV backbone^7^ featuring a TNNT promoter^5^ to enable cardiomyocyte-specific expression. A MYC NLS (PAAKRVKLD) as well as a FLAG tag (DYKDDDDK) were added each separated by GS-linker sequences.

#### PCR

Single-stranded primer deoxyribonucleotides (Integrated DNA Technologies (IDT)) were resolubilized (100 μM) in nuclease-free water. PCR reactions with plasmid and genomic DNA templates were performed with Platinum SuperFi II PCR Master Mix (Thermo Fisher Scientific) according to the manufacturer’s protocol. PCR reactions were purified by DNA agarose gel electrophoresis and subsequent DNA extraction using a Monarch DNA Gel Extraction Kit (New England Biolabs (NEB)).

#### DNA digestion with restriction endonucleases

Samples were digested with NEB restriction enzymes according to the manufacturer’s protocol in a total volume of 40 μl with 1–3 μg of plasmid DNA. Afterwards, DNA fragments were purified by agarose gel-electrophoresis and subsequent purification using Monarch DNA Gel Extraction Kit (NEB).

#### Ligation and Gibson assembly

Concentrations of agarose-gel purified DNA fragments were determined by a spectrophotometer (NanoDrop 1000, Thermo Fisher Scientific). Ligations were carried out at room temperature for 5–10 min, with 50–100 ng backbone-DNA (DNA fragment containing the ori) in a 20 μl volume, with molar backbone:insert ratios of 1:1–3, using T4 DNA ligase (Quick Ligation Kit, NEB). Gibson assemblies were performed with 75 ng of backbone DNA in a 15 μl reaction volume and molar backbone:insert ratios of 1:1–5, using NEBuilder HiFi DNA Assembly Master Mix (2×) (NEB) for 20–60 min at 50 °C.

#### DNA agarose gel-electrophoresis

1% (m/m) agarose (Agarose Standard, Carl Roth) gels were prepared in 1× TAE buffer and 1:10,000 SYBR Safe stain (Thermo Fisher Scientific). Gel electrophoresis was carried out for 20-40 min at 100 V. For size determination, 1 kb Plus DNA Ladder (NEB) was used. DNA samples were mixed prior to loading with Gel Loading Dye (Purple, 6×) (NEB).

#### Bacterial strains (E. coli) for molecular cloning

Chemically competent E. coli K12 cells (NEB Stable) were used for transformation of circular plasmid DNA. For plasmid amplification, carbenicillin (Carl Roth) was used as a selection agent at a final concentration of 100 μg/ml. All bacterial cells were incubated in Lysogeny Broth (LB) medium or on LB agar plates, including the respective antibiotics.

#### Bacterial transformation with plasmid DNA

Transformation was performed by mixing 1-5 μl of ligation- or Gibson-reaction mixture with 50 μl of thawed, chemically competent cells, which were incubated on ice for 30 min before heat shocking at 42 °C for 30 s. Afterward, cells were incubated on ice for 5 min and mixed with 450 μl of SOC-medium (NEB). Transformed cells were then plated on agar plates containing an appropriate type and concentration of antibiotics according to the supplier’s information. Plates were incubated overnight at 37 °C.

#### Plasmid DNA purification and Sanger sequencing

E. coli colonies with correct potential constructs were inoculated from agar plates in 2 ml LB medium at 37 °C with the respective antibiotics, and incubated for at least 6 h or overnight. Plasmid DNA was extracted with a Monarch Plasmid Miniprep Kit (NEB) according to the manufacturer’s protocol, and sent out for Sanger sequencing (GENEWIZ, Azenta Life Sciences). Sanger-sequencing-validated clones were inoculated in 100 ml LB medium overnight at 37 °C containing the respective antibiotic selection agent. Plasmid DNA was extracted using a Plasmid Maxi Kit (QIAGEN).

### Cell culture

#### Maintenance

Cells were cultured at 37 °C, 5% CO2, and an H2O-saturated atmosphere.

HEK293T (ECACC: 12022001, Sigma-Aldrich) *and HeLa* cells were maintained in advanced DMEM (Gibco, Thermo Fisher Scientific) supplemented with 10% FBS (Gibco, Thermo Fisher Scientific), GlutaMAX (Gibco, Thermo Fisher Scientific), 100 μg/ml Penicillin-Streptomycin (Gibco, Thermo Fisher Scientific), 10 μg/ml Piperacillin (Sigma-Aldrich), and 10 μg/ml Ciprofloxacin (Sigma-Aldrich). Cells were passaged at 90% confluence by removing the medium, washing with DPBS (Gibco, Thermo Fisher Scientific) and detaching the cells with Accutase solution (Gibco, Thermo Fisher Scientific). Cells were then incubated for 5–10 min at room temperature until a visible detachment of the cells was observed. Accutase was subsequently inactivated by addition of pre-warmed DMEM including 10% FBS and all supplements. Cells were then transferred into a new flask at an appropriate density.

#### iPSCs

Human induced pluripotent stem cells were either commercially available (WTC11) or previously self-generated and characterized iPSCs^6^. iPSCs were incubated in Essential 8 (E8) Flex medium (Thermo Fisher Scientific, A2858501) on (v/v) Vitronectin-coated (A31804, Thermo Fisher Scientific) plates. At 70% confluency, the cells were subcultivated using StemMACS Passaging Solution XF (Miltenyi Biotec) by incubating the cells for 6 min at room temperature. Subsequently, StemMACS Passaging Solution XF was removed by aspiration, and hiPSC colonies were harvested in E8 flex medium and chopped using a 1000 μl pipette tip. Collected cells were seeded on 6-well plates at appropriate cell densities.

#### iPSC-derived cardiomyocytes

iPSC lines were differentiated into cardiomyocytes in 12-well format, using the StemMACS™ CardioDiff Kit XF, human (Miltenyi Biotec) and following the manufacturers instructions. Cells were seeded as single cells on Geltrex LDEV-Free Reduced Growth Factor Basement Membrane Matrix coating.

#### HEK293T transfection and cell line generation

Cells were detached with Accutase as described above, seeded into 96-well plates at 25k cells/ well in 200 µl media and transfected 24 hours post-seeding according to the manufacturer’s protocol (jetOPTIMUS, Polyplus).

To create a RBM20^P638L^ or RBM20^WT^ cell line, HEK293T cells were transfected with the corresponding transposon plasmid and a PiggyBac transposase expression plasmid at a ratio of 2:1. Three days after transfection, cells were selected with 1 µg/ml puromycin (A1113803, Thermo Fisher Scientific) for at least 10 days before conducting subsequent experiments.

#### hiPSC transfection and cell line generation

hiPSCs were passaged using Accutase (Sigma, A6964-500ML) for 10 min at 37 °C, sheared to single cells by pipetting using a 1000 μl tip and diluted in E8 flex medium containing 10 μM ROCK inhibitor Y27632. hiPSCs were harvested at 200 rcf for 5 min and resuspended in E8 flex medium containing 10 μM ROCK inhibitor Y27632. Cell number was determined using a Neubauer improved cell-counting chamber (Carl Roth, PK361), and hiPSC were then seeded on vitronectin-coated 24-well plates at a density of 75k cells/well.

hiPSCs were transfected using the Lipofectamine™ Stem Transfection Reagent (Thermo) according to the manufacturer’s instructions with the following modifications: Shortly before transfection, media was exchanged for 300 µl of fresh media, adding 150 µl of transfection mix to the well during transfection (containing a total amount of 1,5 µg of DNA). Media was exchanged again on the next day.

The hiPSC reporter cell lines were generated by transfecting the corresponding transposon plasmid and a hyperactive heptamutant PiggyBac transposase expression plasmid at a ratio of 2:1. Three days after transfection, cells were selected with 1 µg/ml puromycin (A1113803, Thermo Fisher Scientific) for at least 10 days before conducting subsequent experiments.

### AAVMyo production

AAVs were produced as previously described^5^. Briefly, HEK-293T cells (Stratagene/Agilent) were plated into 150 mm dishes and were transiently transfected two days later using polyethylenimine (PEImax, Polysciences, 24765) as a transfection agent and a 3-plasmid system: pAdH to supply the adeno-helper function, pRep2Capmyo^7^ to produce the Rep and Cap proteins and the transgene, which produced the ITR (Inverted Terminal Repeat)-flanked viral genome. Three days later cells and cell culture supernatant were collected and processed separately. The cell lysate was resuspended in a benzonase buffer and subjected to four freeze-thaw cycles. The cell lysate was then treated with Benzonase® endonuclease (Merck, 1016950001) to remove non-encapsidated nucleic acid. The cell lysate was subsequently centrifuged twice at 4000g to remove the cell debris. The cell culture supernatant was processed as previously described^8^. Briefly, 31.3 g of Ammonium sulfate per 100 ml of supernatant were added, mixed overnight at 4°C, followed by a centrifugation of 45min at 3200 g. The pellet was resuspended in a benzonase buffer. Four layers of iodixanol gradient solution (15, 25, 40 and 60%) were overlayed with all samples (cell lysates and cell culture supernatant precipitate), followed by a centrifugation for 2.5 h at 183,400×g (in average) in a 70Ti rotor. The interphase between 40 and 60% was collected, buffer exchanged using dialysis tubing over two days and concentrated in Amicon® Ultra Centrifugal Filter columns. The viral titer was determined by ddPCR in a QX200 Droplet Digital PCR System (BioRad). Two primer/probe sets were used to target the ITRs and the TNT enhancer. The purity was assessed by Silver Staining.

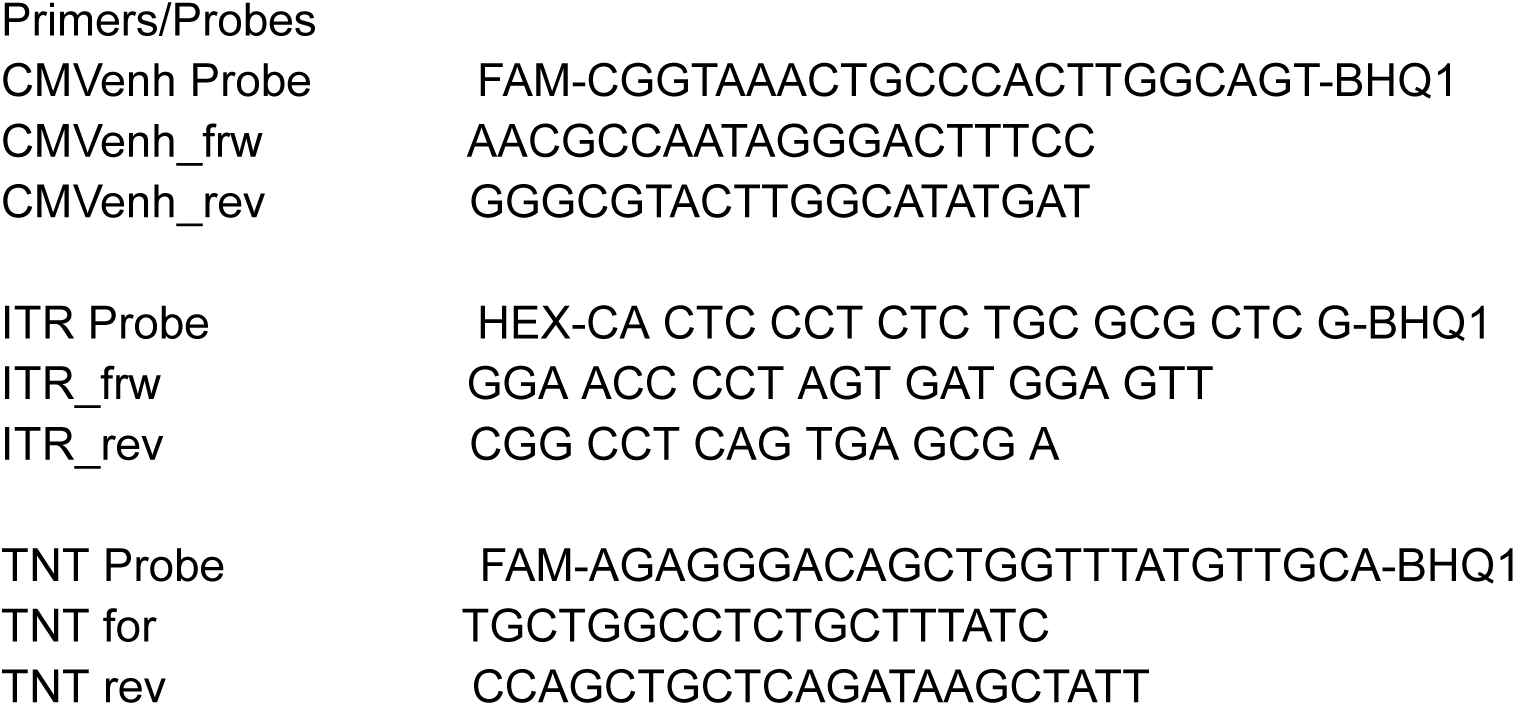

### Animal ethics

All animal procedures in this study followed the EMBL Guidelines for the Use of Animals in Experiments and received approval from the Institutional Animal Care and Use Committee (IACUC). Additional information on the animals and their handling can be found in the references^5,9^.

### Mouse AAVMYO injections

Mice were injected with AAVMYO expressing the N-terminal NLS tagged RBM20 specific binder or an equal volume of PBS into the tail vein, either at an age of 4 weeks or 30 weeks. The total virus amount injected was either 1 or 2e12 vg/mouse (approximately equivalent to 8.33E+13 vg/ kg). Mice were sacrificed after 12 weeks post infection and organs were collected for subsequent analysis.

### Echocardiography

Mice were anesthetized with 2.5% isoflurane (CP-Pharma, Germany), and anesthesia depth was verified by evaluating reflex responses prior to echocardiographic assessment. Heart rate and respiratory rate were continuously monitored throughout the procedure. Body temperature was maintained using a heating pad. Echocardiographic imaging was conducted with the Vevo F2 Imaging System equipped with an UHF46x Transducer (FUJIFILM VisualSonics, Inc., Canada). B-mode and M-mode images were acquired in both short- and long-axis views at the midpapillary muscle level. Left ventricular end-diastolic and end-systolic diameters were measured, and ejection fraction (EF) and fractional shortening (FS) were calculated using the LV trace tool in the VevoLab software, employing the Teicholz equation across a minimum of five cardiac cycles.

### RNA isolation

#### Cell lines

For RNA purification from cell lysates, the Monarch Total RNA Miniprep Kit (NEB) was used. For experiments with high sample numbers, the Quick-RNA 96 Kit (Zymo Research) was used according to the manufacturer’s protocol. Purified RNA was stored at −80 °C.

#### Tissue

A piece of left ventricular tissue was homogenized in 600 μl PBS using tubes with metallic beads and a Fastprep homogenizer, applying three 20-second cycles at a speed of 4 m/s. The homogenate was centrifuged, and the resulting pellet was resuspended in TRIzol (Invitrogen). RNA extraction and DNase I treatment were carried out as previously described, following the manufacturer’s protocol for the Direct-zol RNA Miniprep Plus Kit (Zymo Research). RNA quality was assessed with a Bioanalyzer RNA 6000 Nano Kit (Agilent) according to the standard manual, and only RNA samples with RIN values above 8 were used for further experiments.

### RT-qPCR

#### Cell lines

The Luna® Universal One-Step RT-qPCR Kit (NEB) was used according to the manufacturer’s instructions. Reactions were run in 384-well plates (10 μl per well) in technical duplicates. The reaction was performed using the Applied Biosystems QuantStudio 12K Flex Real-Time PCR system (v.1.4) and analyzed with the Design and Analysis software (v2.8.0).

#### Tissue

For quantitative reverse transcription PCR (RT-qPCR), cDNA was synthesized using SuperScript IV (Thermo Fisher Scientific) following the manufacturer’s protocol, with the addition of 0.5 mM each dNTP (NEB), 2.5 μM oligo-dT (Thermo Fisher Scientific), 1.25 μM random hexamer primers (Invitrogen), 5 mM DTT (Thermo Fisher Scientific), 2 U/μl RNase inhibitor (Invitrogen), 1× SSIV buffer (Thermo Fisher Scientific), and 10 U/μl SSIV reverse transcriptase (Thermo Fisher Scientific) per reaction. Each reaction contained between 10 ng and 1 μg of total RNA, with RNA input equalized across samples originating from the same replicate within the same experiment.

One-step qPCR was carried out under the following conditions: 95 °C for 10 min, followed by 40 cycles of 95 °C for 15 s and 60 °C for 1 min, using SYBR Green Master Mix (Thermo Fisher Scientific) and the primers listed below. Reactions were run on an Applied Biosystems StepOnePlus Real-Time PCR System (272006365) with StepOne Software v2.3.

Data analysis was performed using the ΔΔCt method, normalizing to GAPDH as the housekeeping gene and to a control sample for each experiment. All qPCR graphs present fold-change values (FC, 2^-ΔΔCt).

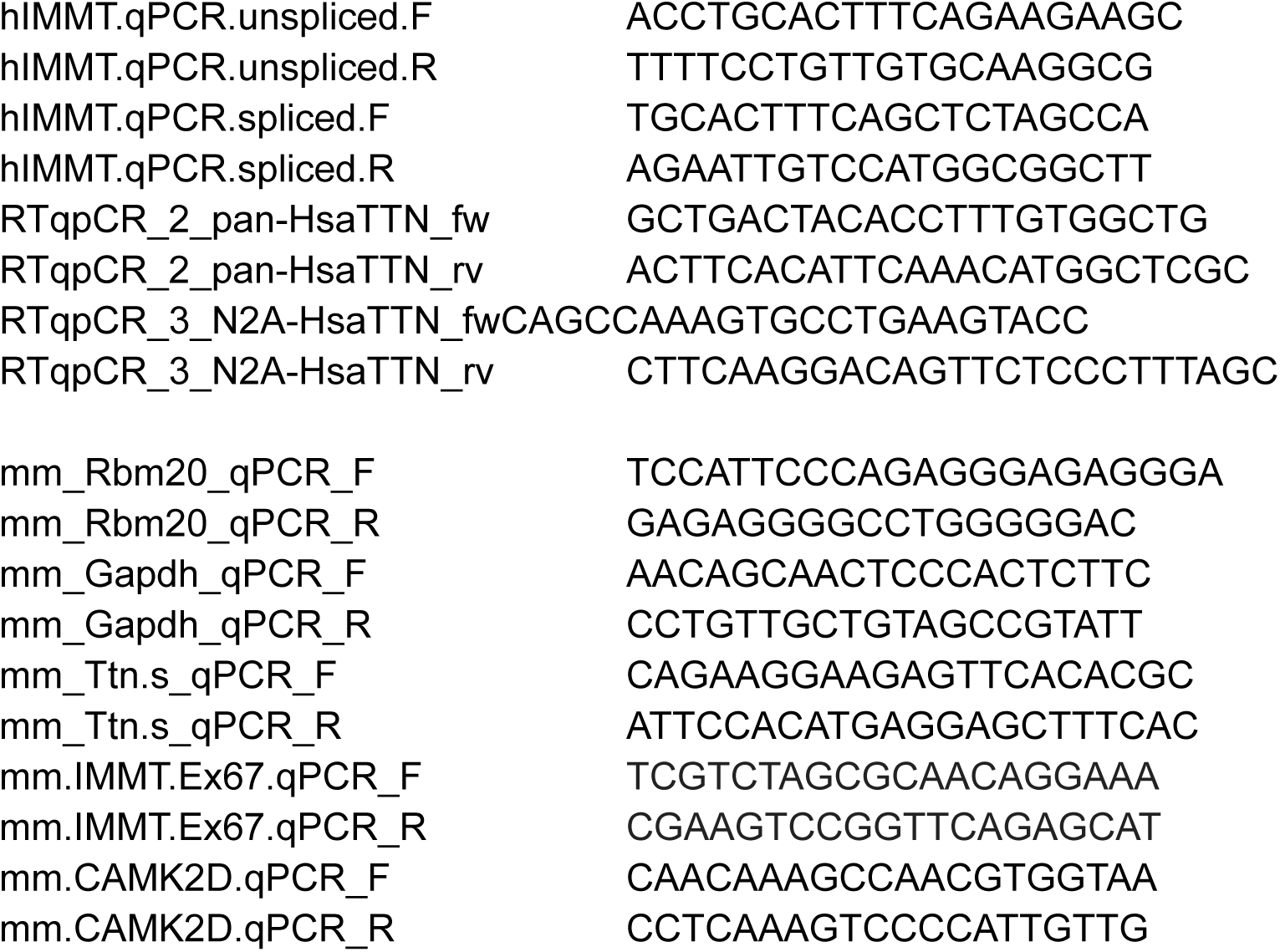

### Bulk RNASeq

The isolated RNA from left ventricle tissue with RIN values above 8 were used as input material to be processed with the NEBNext® Ultra II Directional RNA Library Prep Kit for Illumina® (E7760L) with prior depletion of rRNA by using NEBNext® rRNA Depletion Kit v2 (Human/ Mouse/Rat, E7400L). Per sample 500 ng of total RNA was used as starting material for the rRNA depletion, of which 50 ng were then used for the library prep kit according to the provided manual. The recommendations for size selection of libraries with insert sizes larger than 300 bp were followed after the adapter ligation. The NEBNext® Multiplex Oligos for Illumina® (96 Unique Dual Index Primer Pairs Sets) was used to obtain dual indexed final libraries. The obtained final libraries had a median size between 300-400 bp, and sixteen samples were multiplexed and sequenced with Illumina NextSeq 2000 to obtain at least 50 million raw reads per sample (P3 flow cell, paired end, 100 cycles for read1 and read2 respectively, and 8 cycles for each index).

For iPSC-derived cardiomyocytes, a non-strand-specific polA-enriched library was generated with the NGS RNA Library Prep Set (PT042) (Novogene). Sequencing was performed on the Illumina NovaSeq X Plus to achieve at least 100 million raw reads per sample.

### Bulk RNA seq data analysis

Sequencing data were processed with the RNA-seq module of snakePipes^10^, using read trimming enabled (--trim) and the alignment workflow (-m alignment). Reads were aligned with STAR to the Homo sapiens reference genome (Ensembl GRCh38) together with transcriptome annotations from Ensembl release 114. For mouse datasets, reads were aligned to the GRCm38 reference genome using GENCODE annotation release M19.

Alternative exon usage was quantified with rMATS-turbo^11^. For each comparison displayed in the heatmaps, we used the percent spliced-in (PSI) values reported by rMATS at the replicate level. Heatmaps were centered on a curated set of RBM20 target exons, and PSI values were mean-centered across samples for visualization.

For the classification of exons depicted in Figure 1g, RNA sequencing coverage was aggregated per exon from position-level depth data and normalized within each sample by dividing per-exon coverage by the total coverage across all exonic positions for that sample. For each exon, three two-sided Welch’s t-tests were performed: (i) Diseased vs WT (D vs WT; tests for disease effect), (ii) Treated vs Diseased (T vs D; tests for treatment effect relative to disease), and (iii) Treated vs WT (T vs WT; tests for recovery to wild-type). Additionally, two formal TOST (Two One-Sided Tests) equivalence tests were performed to assess statistical equivalence: (a) Is treatment statistically equivalent to disease? (tests whether treatment failed to help), and (b) Is treatment statistically equivalent to WT (tests whether treatment achieved full recovery). TOST uses equivalence bounds of ±(1/2) × |WT_mean - Disease_mean| for each exon and declares equivalence when p_TOST < 0.05 (both one-sided tests reject the null hypothesis of difference). TOST provides formal statistical hypothesis testing for equivalence, in contrast to deterministic mean difference comparisons. Classification categories (color-coded): Rescue (green) = disease effect present (D≠WT, p<0.05) AND treatment statistically NOT equivalent to disease (TOST p≥0.05) AND treatment statistically equivalent to WT (TOST p<0.05, indicating full recovery); Improvement (light green) = disease effect present AND treatment NOT equivalent to disease AND treatment NOT equivalent to WT AND treatment mean falls directionally between disease and WT means with significant differences from both (p<0.05 for T vs D and T vs WT, indicating partial but significant improvement); Unclear (grey) = disease effect present AND treatment NOT equivalent to disease AND treatment NOT equivalent to WT AND treatment mean between disease and WT BUT differences not statistically significant (p≥0.05 for at least one comparison, indicating ambiguous improvement); Overcompensation (red) = disease effect present AND treatment NOT equivalent to disease AND treatment mean overshoots WT (more extreme than wild-type, indicating potential overcorrection); No_Rescue (light red) = disease effect present (D≠WT, p<0.05) AND either (a) treatment statistically equivalent to disease (TOST p<0.05, indicating no improvement) OR (b) treatment mean does not fall directionally between disease and WT (moved in wrong direction). Not shown are exons with no significant disease effect detected (D=WT, p≥0.05, making rescue assessment not applicable). Meta-isoforms were constructed by merging all overlapping exon annotations per gene from the Homo sapiens GRCh38.108 GTF annotation (Ensembl release 108) to create a union of all possible exonic sequences. For the TTN-IC isoform, only exons from the specific transcript ENST00000589042 (TTN-IC cardiac isoform) were included rather than all TTN transcripts. Statistical significance threshold α=0.05 was used for all tests. Welch’s t-test (equal_var=False) was chosen for robustness with small sample sizes (n=3 per group) and potentially unequal variances between groups.

### Cardiomyocyte isolation

For RBM20 immunostaining, cardiomyocytes were isolated using a Langendorff-free method as previously described^12^. In brief, the mouse was euthanized, and the right ventricle was immediately flushed with a 7 ml EDTA-containing buffer. After clamping the ascending aorta, the heart was placed in a Petri dish with EDTA buffer, and an additional 10 ml of EDTA buffer was injected into the left ventricle. The heart was then perfused with a 3 ml perfusion buffer and transferred to a dish containing collagenase. Subsequently, 50 ml of collagenase buffer was injected into the left ventricle, after which the heart was placed in 3 ml collagenase buffer and minced into small fragments. A total of 5 ml stop solution containing 1% FBS was added, and the cell suspension was passed through a 100 μm cell strainer, followed by gravity settling to enrich for cardiomyocytes. One additional gravity-settling step was performed before plating the cells on laminin-coated coverslips in tissue culture plates (5 μg/ml in PBS, 23017015, ThermoFisher) in DMEM/F12 with 10% FBS. After 2 h, cells were fixed in 4% methanol-free formaldehyde (FA, 28908, ThermoFisher) for 10 min at room temperature and stored in PBS until staining and imaging.

### Immunofluorescence

#### Isolated Primary Cardiomyocytes

After a single PBS rinse, FA-fixed cells were permeabilized with 0.5% Triton X-100 (Merck) in PBS for 5 min at room temperature (RT). To block nonspecific antibody binding, they were incubated in 2% BSA (Sigma) in PBS for 1 h at RT. Primary antibody staining was performed overnight at 4 °C using a 1:250 dilution of primary antibodies in 1% BSA in PBS (anti-RBM20: Invitrogen PA5-58068, anti-alpha-Actinin Abcam ab9465). The residual primary antibody was removed by three washes in 2% BSA in PBS, each lasting at least 5 min at RT. Cells were then incubated with fluorescent secondary antibodies (AlexaFluor, Invitrogen) diluted 1:500 in 1% BSA in PBS for 1 h at RT in the dark, followed by two additional washes in 2% BSA in PBS for at least 5 min each at RT in the dark. Then, cells on coverslips were mounted with ProLong Gold antifade reagent containing DAPI (Invitrogen) and stored at 4 °C in the dark until imaging.

#### iPSC-derived cardiomyocytes

Cells were prefixed by replacing half of the medium with 10 % formalin diluted in PBS for 5 min at room temperature. The rest of the medium was then removed, and the cells were washed with PBS and then fixed with 10 % formalin for 10 min at room temperature. After removing the formalin and washing 3 times with PBS (5 min per wash step), cells were permeabilized with 1 % Triton X-100 in PBS for 2 h at room temperature. Unspecific binding sites were blocked with 1 % BSA diluted in 1 % Triton X-100 (blocking buffer). Cells were incubated with primary antibody (rabbit anti-RBM20, Thermo Fisher Scientific # PA5-58068) diluted 1:250 in blocking buffer overnight at 4 °C. After washing three times with PBS, cells were incubated with the secondary antibody (Cy5-labeled goat anti-rabbit, Thermo Fisher Scientific # A10523) diluted 1:500 in PBS + 1 % BSA for 2 h at room temperature in the dark. The solution was aspirated, and cells were incubated with 1 µg/ml Hoechst 33342 diluted in PBS and incubated for 10 min for nuclear staining before washing twice with PBS. Stained cells were stored in PBS before, during, and after imaging.

### Confocal microscopy

#### Isolated Primary Cardiomyocytes

Confocal imaging was performed using a Zeiss LSM900 microscope equipped with 405 nm (5 mW), 488 nm (10 mW), 561 nm (10 mW), and 640 nm (5 mW) lasers. A Plan-Apochromat 40×/ 0.95 Corr M27 air objective (FWD = 0.25 mm) was used. Fluorescence detection was carried out with three Gallium Arsenide Phosphide photomultiplier tubes (GaAsP-PMT), while a standard PMT was used for transmitted light detection.

Detection and quantification of granules were performed using the ComDet v.0.5.5 plugin for ImageJ (v 1.54p)^4^ using maximum intensity projection for each Z-stack and the same intensity settings across all images.

#### HEK293T cells and iPSC-derived cardiomyocytes

Confocal imaging was conducted at 63x magnification on the Leica SP5 system (Leica Microsystems) using the LAS AF software.

Images were processed using a standardized computational pipeline implemented in Python. Nuclear segmentation was performed using the Cellpose neural network model^13^ with the nuclei-specific architecture. Images were preprocessed through background subtraction using the 5th percentile of non-zero pixels, followed by normalization to the 0-1 range. Contrast-limited adaptive histogram equalization was applied with a clip limit of 0.02 to enhance nuclear boundaries. The Cellpose model was executed with a diameter parameter of 50 pixels, flow threshold of 0.4, and cell probability threshold of 0.0. Detected nuclei underwent morphological filtering based on area and eccentricity criteria. Area thresholds were established at the 10th and 90th percentiles of the nuclear area distribution. Objects with eccentricity exceeding 0.7 were excluded to remove irregularly shaped (i.e. merged or dividing) nuclei. Valid nuclei were relabeled sequentially in the filtered mask. Mean fluorescence intensity was calculated for each nucleus in the RBM20 channel using scikit-image regionprops. For binder-expressing conditions, only cells with red channel intensity levels exceeding the population mean were retained for subsequent analysis. To account for fluorescence spillover from adjacent focal planes, nuclear masks underwent morphological erosion using a disk structuring element with a radius of 2 pixels. Fluorescence intensities were then measured within eroded nuclear regions using regionprops_table, extracting mean intensity values of each cell.

For quantification of co-localization between DAPI and RBM20 channels in iPSC-CMs, the Coloc2 plugin for Fiji (v. 1.54p) with default settings was used. For each condition, six representative regions of interest (ROI), each containing at least five nuclei, were selected; for +dox conditions, only cells expressing mScarlet were taken into ROI.

### Flow cytometry

10 days after doxycycline induction, iPSC-derived cardiomyocytes were detached and transformed to a single-cell suspension using the Multi Tissue Dissociation Kit 3 (Miltenyi) according to the manufacturer protocol for iPSC-derived cardiomyocytes. Flow cytometry was performed on the BD FACSaria II system (controlled with the BD FACSDiva Software(v.6.1.3, BD Biosciences)). Briefly, the main population of the cells was gated according to their FSC-A and SSC-A. Secondly, single cells were gated using FSC-A and FSC-W. Populations were gated and sorted according to their green (FITC) and red fluorescence (PE-A) and then processed for transcriptome and proteome analysis.

### Single nuclei isolation from whole hearts

Nuclei from mouse hearts were isolated using previous described protocols with minor adaptations. Briefly, snap frozen hearts were thawed on ice, and once washed with ice cold PBS. The washed whole heart was then transferred for homogenization into a 2 mL Screw Cap with 3.175 mm diameter stainless steel beads (MP, Lysing Matrix S). The MPI FastPrep Centrifuge was used in a cold room (4°C) and run for 20 seconds at 4.0 m/s, for three rounds, each with a 5 minute pause step in between. Homogenized slurry was transferred to a new 50 ml tube and mixed with 10mL ice cold PBS and centrifuged at 500xg for 2 min at 4°C. The tissue pellet was resuspended in 5 ml 1 x Red Blood Cell Lysis Buffer (Z3141, Promega) –and incubated 5 min at room temperature with manually shaking. Afterwards, 5 ml PBS was added, mixed and followed by centrifugation at 500× g for 2 min at 4°C and an additional washing step with 10 ml PBS. The pellet was then resuspended in 1 ml homogenization buffer (250 mM sucrose, 25 mM KCl, 5 mM MgCl2, 10 mM Tris pH8, 1 mM DTT, 1x protease inhibitor, 0.1% Triton X-100, 0.2 U/ul RNaseInhibitor). Homogenized cells were transferred to a pre-cooled 2 ml douncer (Sigma) and dounced eight times with pestle ‘A’ and 20 times with pestle ‘B’ on ice. Nuclei were filtered through a 70 µM strainer, followed by a 20 µM strainer. Nuclei were centrifuged at 1000× g for 5 min at 4°C and the pellet was resuspended in 2 ml homogenization buffer. Nuclei solution was slowly layered dropwise on a 10 ml sucrose cushion (1M sucrose, 2 mM CaCl2, 2 mM MgCl2, 10 mM Tris pH 7.5, 0.2 U/ul RNaseInhibitor) and centrifuged 1000× g for 10 min at 4°C. The pellet was washed with 2 ml homogenization buffer and resuspended in 0.2 ml PBS (calcium and magnesium free) with 2% BSA and 0.2 U/μl RNasin® Plus RNase inhibitor (N2615, Promega). Nuclei were then directly stained with Dapi and immediately used to be sorted by flow cytometry. The gating strategy is depicted in the source data, usually 5-10% of the population were pure single nuclei. Isolated single nuclei (approximately 10 000 nuclei per sample) were immediately used for preparing sequencing libraries according to the user Single Cell 3’ Reagent Kit v2 Dual Index manual (10xGenomics) and finished libraries were multiplex (six samples per multiplex) and sequenced with the NextSeq 2000 P3 Reagent Kit (100 Cycles) according to the Single Cell 3’ Reagent Kit v2 Dual Index manual (28 cycles for read 1, 90 cycles for read 2, 10 cycles for i7 index and 10 cycles for i5 index). We aimed for 200 million reads per single sample.

### SnRNA-seq analysis

After demultiplexing, obtained reads were aligned to the mouse transcriptome (GRCm39-2024) with included annotation of the Binder sequence, using Cell Ranger (v.9.0.1, 10X Genomics) count command, for each sample separately. After that, all cell and read counts were aggregated using Cell Ranger aggr command.

All analyses after alignment were run in Python with Scanpy 1.11.5, starting from the Cell Ranger aggr filtered matrix: 64,305 nuclei with a median of 1,667 UMIs and 1,015 genes per nucleus. Nuclei were kept if they had 300–3,000 detected genes, 300–8,000 UMIs, ≤ 1% mitochondrial (mt-) and ≤ 2% ribosomal (Rps, Rpl) counts. This left 62,143 nuclei and 33,697 genes. Counts were scaled to 10,000 per nucleus (normalize_per_cell) and log-transformed (log1p). We selected 3,160 highly variable genes (HVGs; Scanpy defaults), regressed out UMI count and mitochondrial fraction, scaled each gene (maximum 10) and computed 50 principal components (ARPACK). Harmony (harmonypy v. 0.0.9) corrected the components for mouse of origin. A 30-nearest-neighbour graph on the first 13 Harmony components was used for UMAP (min_dist 0.2, spread 2) and Leiden clustering (resolution 1.1, 26 clusters). Clusters were annotated from the markers below and from Wilcoxon rank-sum cluster markers. Four clusters (2,898 nuclei) that were doublets or had no clear identity were removed.

| **Cell type** | **Markers** |
|---|---|
| Cardiomyocytes (vCM, aCM) | *Ttn, Ryr2, Mybpc3, Mlip, Rbm20; atrial: Nppa, Myl7, Myl4* |
| Fibroblasts (FB) | *Dcn, Negr1, Abca8a, Pdgfra, Gsn* |
| Endothelial cells (EC) | *St6galnac3, Vwf, Egfl7, Ldb2; endocardial: Npr3, Smoc1, Inhba, Postn* |
| Lymphatic EC | *Mmrn1, Ccl21a, Prox1, Pdpn* |
| Pericytes (PC) | *Rgs5, Abcc9, Kcnj8* |
| Smooth muscle cells (SMC) | *Myh11, Tagln, Acta2* |
| Myeloid cells | *Fmn1, Mrc1, Rbm47, Cd163* |
| Lymphoid cells | *Ptprc, Skap1, Arhgap15* |
| Neural cells (NC) | *Nrxn1, Nrxn3, Cdh19, Plp1, Sox10* |
| Adipocytes (AD) | *Acacb, Pde3b, Plin1, Pparg* |

Cardiomyocytes, endothelial cells and fibroblasts were subclustered to resolve cell states. For each lineage, the post-QC raw counts were normalised to 10,000 per nucleus (normalize_per_cell) and log-transformed (log1p), then processed as above: HVG selection, regression, scaling, 50 principal components, Harmony on mouse and a 50-nearest-neighbour graph. Subclusters were annotated from Wilcoxon marker genes and Pearson correlation of their mean expression profiles. Subclusters without a clear identity were removed. The final dataset had 56,353 nuclei in 15 cell types: EC and FB states were used as cell types, and CM states were kept as states within vCM and aCM.

Since seven mice were male and three female (WT_PBS 2 M; WT_Binder 2 M; HOM_PBS 2 M and 1 F; HOM_Binder 1 M and 2 F), we included sex as a covariate for the differential expression models, and six sex-related genes (*Xist, Ddx3y, Eif2s3y, Uty* and *Kdm5d*) were removed before highly variable gene selection in the distance analysis.

#### Cell-type and cell-state abundance

Cell-type proportions in each condition were compared with WT_PBS using Scanpro 0.5.0, a Python implementation of propeller. For each comparison, per-mouse proportions of the two groups were logit-transformed and tested with a linear model and robust empirical-Bayes moderated t-tests. P-values were adjusted across cell types with the Benjamini–Hochberg (BH) method. CM states were tested the same way, as proportions of their own cell type (vCM1–6 within vCM).

#### Transcriptional distance to PBS-injected WT mice

For each cell type, we measured how far each nucleus lays from the PBS-injected WT state of that cell type. Within the cell type, 2,000 HVGs (Seurat flavour) were selected from the ambient-corrected log-normalised expression, with Xist, Tsix and the four Y-chromosome genes removed beforehand because the groups differ in sex, scaled (maximum 10) and reduced to 30 principal components. Each PBS-injected WT mouse with ≥ 10 nuclei of the cell type served as a reference, represented by the centroid of its nuclei. The distance of a nucleus was its mean Euclidean distance to the centroids of the reference mice other than its own, so WT nuclei were never compared with a centroid that included them. Cell types with fewer than 50 nuclei, or fewer than two reference mice, were not analysed.

Per-mouse median distances (mice with ≥ 10 nuclei of the cell type) were compared with PBS-injected WT by t-tests from a one-way linear model of the four groups (pooled variance). P-values were BH-adjusted across cell types.

#### Pseudobulk differential expression

Ambient-corrected counts were summed per mouse and cell type, giving one pseudobulk per mouse: the animal is the biological replicate. Pseudobulks from fewer than 10 nuclei were excluded, which left all 10 mice for most cell types, 9 for lymphatic endothelial and lymphoid cells, and 5 for adipocytes.

Genes were kept if they reached 10 counts at the median library size (as CPM) in at least as many pseudobulks as the smallest group, and 15 counts in total, following edgeR’s filterByExpr. Differential expression was tested per cell type with PyDESeq2 0.5.4, design ∼ sex + condition. Cook’s-distance outlier refitting and independent filtering were on, and log2 fold changes were not shrunk. Genes with BH-adjusted P < 0.05 and |log2 fold change| > 0.5 were called differentially expressed genes (DEGs).

Every group comparison used the mouse as the biological replicate (PBS-injected WT n = 2, Binder-injected WT n = 2, PBS-injected RBM20-R636Q n = 3, Binder-injected RBM20-R636Q n = 3). Per-nucleus tests were used only within a condition (Binder-positive vs Binder-negative nuclei), to define state markers, and as a check on the pseudobulk results. Tests were two-sided unless stated otherwise, and P-values were BH-adjusted as described.

Software: Python [version] with Scanpy 1.11.5, anndata 0.12.19, harmonypy [version], PyDESeq2 0.5.4, Scanpro 0.5.0, GSEApy 1.3.2, NumPy 2.4.6, SciPy 1.17.1, pandas 2.3.3, Matplotlib 3.11.2, seaborn [version], matplotlib-venn 1.1.2 and adjustText 1.4.0.

### Mass spectrometry for TTN peptide quantification

Cell pellets were subjected to direct lysis using a proprietary lysis buffer, followed by heat denaturation at elevated temperature for 10 min. Following cooldown to room temperature, tryptic in-solution digestion was performed at 37°C for 4 h to generate peptides suitable for mass spectrometric analysis. Resulting peptides were purified using solid-phase extraction spin columns to remove lipids and other contaminants, thereby enhancing sample purity. Purified peptides were dried using a vacuum concentrator and stored at -20°C until analysis.

Peptide samples were analyzed on a Vanquish Neo liquid chromatography system coupled to an Orbitrap Astral mass spectrometer equipped with a FAIMS interface (Thermo Fisher Scientific). Chromatographic separation was performed with a 30-minute gradient, using a ReproSil Saphir 100 C18 1.5 µm - 300 x 0.075 mm IEC column. Data-independent acquisition (DIA) mass spectrometry was applied for comprehensive, unbiased proteomic profiling.

Raw mass spectrometry files were processed using Spectronaut 20 (Biognosys) employing directDIA search methodology. Searches were performed against a human proteome database downloaded from UniProt (March 2025). Default BGS factory settings were applied.

### Quantification and statistical analysis

Statistics were calculated as specified in each figure using Prism (v.10, GraphPad). Mean and standard deviation (SD) were calculated across biological replicates. No data were excluded from the analyses.

